# Memory-dependent steering explains lane drift and path shortening in ant trails

**DOI:** 10.64898/2026.12.25.776768

**Authors:** Oran Ayalon, Yael Heyman, Aviram Gelblum, Nimrod Nir, Hillel Aharony, Efi Efrati, Ehud Fonio, Ofer Feinerman

## Abstract

How do ants progressively straighten their pheromone trails without knowing the geometry of the path they follow? We investigate this question by forcing ants to establish wavy trails between their nest and a food source and observing how these trails evolve once the constraint is removed. We find that the two opposing streams of ants occupy separate trails whose amplitudes gradually decrease. Surprisingly, as the trails straighten, they also drift longitudinally in opposite directions, progressively separating in phase. At later times, ants increasingly abandon these trails by taking shortcuts. To account for these dynamics, we propose a minimal steering rule that incorporates memory into Weber-law sensing of the pheromone contrast between the antennae. The memory timescale allows the rule to interpolate between steering in response to the contrast itself and steering in response to its temporal rate of change. While the instantaneous steering rules we tested do not reproduce the observed phase drift, incorporating short-term memory of the Weber contrast accounts for the observed dynamics. We derive a macroscopic equation that links this microscopic steering rule to the collective drift and smoothing of the trails. The theory predicts a quantitative relationship between the rates of these two processes, which is supported by experiments across different trail geometries and wavelengths. Finally, simulations show that the relative drift of the two trails makes stochastic shortcuts more likely, suggesting that continuous trail deformation facilitates the discovery of even shorter routes. More generally, our work illustrates how controlled perturbations of collective patterns can provide insight into individual sensory mechanisms that are difficult to probe directly.

## INTRODUCTION

Pheromone trails are a paradigm of stigmergy: ants deposit a chemical cue, the cue biases the motion of other ants, and the colony builds transport routes that no individual plans [1–5]. These routes tend to become shorter with use [6–9], a property that has inspired a whole class of optimization algorithms [10]. Experimental work has mostly addressed *discrete* route selection: given branches of different lengths, pheromone feedback concentrates traffic on the shorter one [6–8, 11], and colonies can switch abruptly from an imposed detour to a newly discovered shortcut [12]. How the geometry of a *single* trail is continuously rewritten by its own traffic has received far less attention.

Two classical ideas address this continuous process. Feynman attributed the straightness of ant trails to followers that coast across the wiggles of the trail they follow, cutting each bend slightly [13, 14]; Bruckstein formalized a related pursuit rule and proved convergence to the straight segment [15].

Neither of these explanations explicitly considers the fact that ants follow chemical trails. Chemical gradients can be sensed in two ways: by comparing concentrations at different locations on the body, or by comparing concentrations over time as the organism moves. Ants use the first strategy, comparing pheromone signals between their antennae, a mechanism known as tropotaxis [2, 16, 17]. In particular, Perna et al. found that the turning response approximately follows Weber’s law, depending on the difference between the two signals normalized by their sum [18], a rule also adopted in theoretical models [19–21]. The second strategy is exemplified by bacterial chemotaxis, where *E. coli* detects chemical gradients by comparing current and past concentrations along its path [22–24]. This raises the possibility that ants also compare their bilateral pheromone signals over time. Whether, and how, such individual steering rules produce the collective reshaping of a trail has not been tested against the time evolution of a real trail.

Here, we combine experiment, simulation, and theory to address this question by inducing *Tapinoma israele* ants to follow wave-shaped pheromone trails, either sinusoidal or triangular, between their nest and a food source. Under bidirectional traffic, the imposed trails progressively straighten, but not simply through the erasure of curvature. Surprisingly, the two traffic directions occupy distinct lanes that drift longitudinally in opposite directions as their amplitudes decrease. We show that a minimal generalization of Weber-law steering, incorporating memory of the antennal contrast, reproduces these dynamics. From this microscopic rule, we derive a macroscopic description that predicts a quantitative relationship between amplitude decay and phase drift, which is supported by experiments across different trail geometries and wavelengths. Finally, we use simulations to show that the relative drift of the two lanes makes stochastic shortcuts more likely, suggesting that continuous trail deformation facilitates the subsequent emergence of even shorter routes.

## RESULTS

### Imprinting and shortening of wavy trails

Field colonies of *Tapinoma israele* were connected by a bridge to a food source placed on a raised, flat platform. A removable Perspex corridor, following either a sinusoidal or triangular centerline, was placed between the ants’ access point to the platform and the food (SI Appendix, Fig. S1). Ants foraged through the corridor establishing steady bidirectional traffic (20 experiments; 10 sinusoidal, 10 triangular; wavelengths *λ*_0_ = 120 − 300 mm; SI Appendix, Table S1). Within the corridor, outbound and homebound ants preferentially followed separate lanes along opposite walls, switching walls near the extrema and passing one another without exchanging lanes (SI Appendix, Sec. S10 and Fig. S7). This form of lane segregation is known from dense bidirectional ant traffic [25].

Once the corridor was removed, ants initially continued along the same paths, indicating that pheromone trails had been established along the prescribed geometry [Fig. 1(a)]. Under continued ant traffic, these trails progressively shortened, as illustrated by the later snapshot in Fig. 1(b) and the temporal evolution of the mean trail centerline in Fig. 1(c). In this representative sinusoidal experiment, the mean nest–food centerline, initially 33% longer than the straight segment, eventually became only about 1% longer. As we show below, this shortening involves two distinct stages: an initial continuous deformation of the trails (Regime I), followed by the emergence of shortcuts (Regime II).

**FIG. 1:**
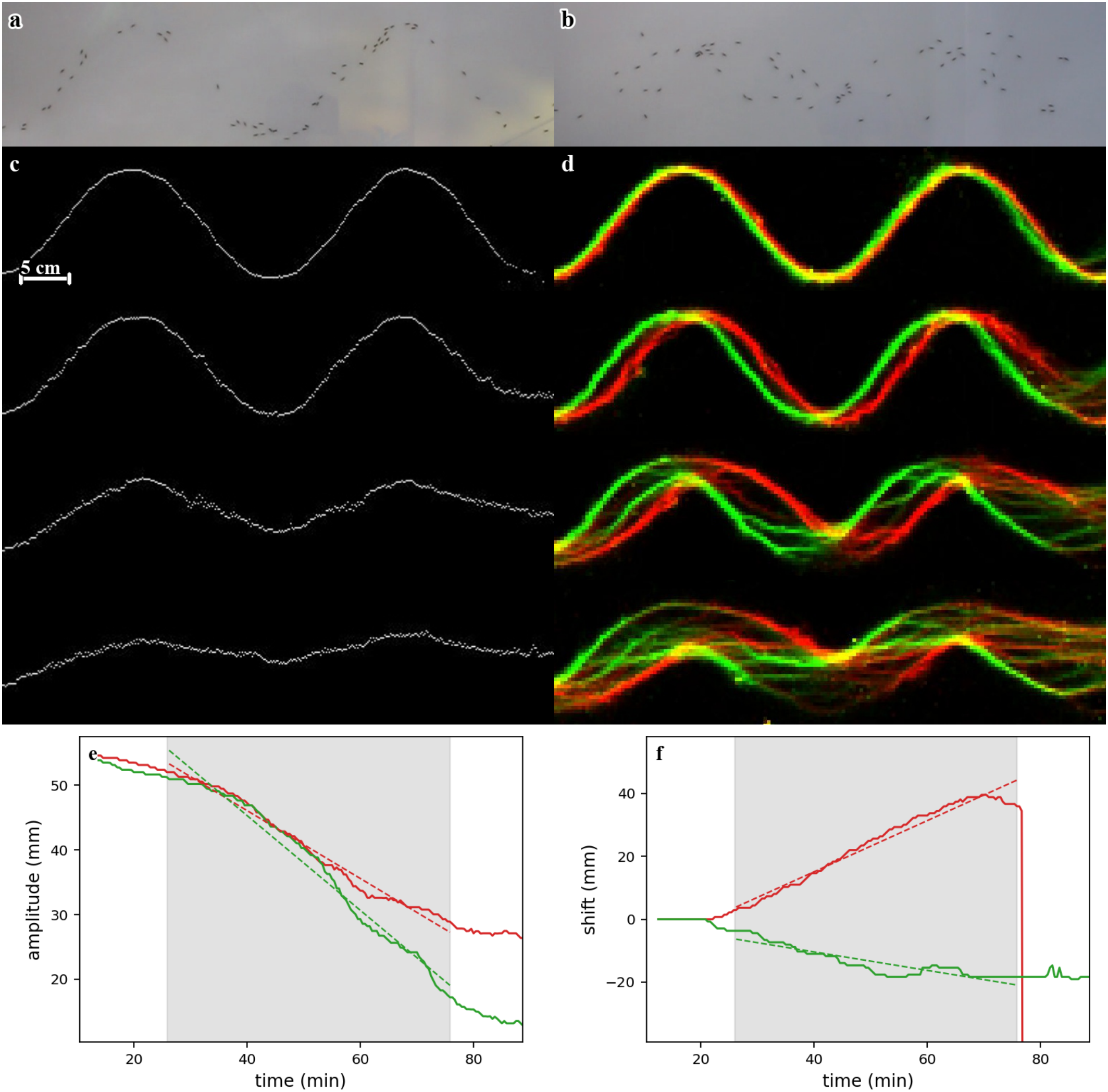
Overview of a representative sinusoidal experiment. (a) The trail immediately after the corridor is removed. (b) The same trail late in the linear regime (58 min). (c) Mean centerline at 13, 30, 58, and 82 min, from top to bottom. The bar is 5 cm. (d) Direction-resolved occupancy at the same times, averaged over 5 min, showing the outward-moving (red, right) and homebound (green, left) trails. (e,f) Amplitude and longitudinal shift of each lane. The grey band is the linear regime used for the dashed fits. Color code as in panel (d).

### Lanes straighten as they drift apart

To investigate how trail shortening proceeds, we tracked all ants and separated them by the sign of their longitudinal velocity. The resulting direction-resolved occupancy maps reveal two adjacent trails, one for each direction of travel, whose temporal evolution is shown in Fig. 1(d). We extracted the ridge *y*_*±*_(*x, t*) of each lane from these maps (SI Appendix, Secs. S15 and S16). The amplitude *A*_*±*_(*t*) and longitudinal shift Δ*x*_*±*_(*t*) of each lane were obtained from the ridge, the latter by cross-correlation with the initial ridge.

During the initial stage of trail shortening, the amplitudes of both lanes progressively decrease [Fig. 1(e)]. Surprisingly, this flattening is accompanied by a systematic longitudinal drift: each lane shifts in the direction of its own traffic, with the outbound lane sliding toward the food and the homebound lane toward the nest [Fig. 1(d,f)]. Thus, as the two lanes flatten, they also gradually separate in phase.

In every experiment there is an initial interval, the linear regime, typically tens of minutes, during which amplitudes and shifts all evolve linearly in time (median *R*^2^ = 0.95), and the four observables leave the linear trend together, more tightly than expected by chance (SI Appendix, Sec. S14). We define the decay rates *a*_*±*_ and drift rates *b*_*±*_ as the slopes in this interval, *A*_*±*_ ≃ *A*_0_−*a*_*±*_*t* and Δ*x*_*±*_ ≃ −*b*_*±*_*t* (sign convention of SI Appendix, Table S1).

Four features hold across the whole data set [Fig. 2]. First, the *relative* drift Δ*b* = *b*_+_ − *b*_−_ has a consistent sign, lanes moving apart along their own directions of travel, in all 18 experiments in which the trail evolves; in the remaining two (triangles with *λ*_0_ = 142 mm) neither lanes nor amplitudes change (*p <* 10^−5^, sign test). Second, the common-mode drift 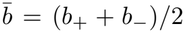 takes either sign (9 positive, 9 negative); it is consistent with a rigid displacement of the pheromone field, e.g. by air currents, which shifts both lanes equally (SI Appendix, Sec. S13). Third, the two lanes lose amplitude at the same rate, *a*_−_ *≃* 1.02 *a*_+_ (*r* = 0.97), even when their absolute drifts differ. Finally, the rate of amplitude decay is strongly correlated with the relative drift rate: across shapes and wavelengths, ⟨*a⟩ /A*_0_ increases approximately with *k*^2^ |Δ*b*| (*r* = 0.89, Spearman *ρ* = 0.90, *p <* 10^−6^, *N* = 20), where *k* = 2*π/λ*_0_ [Fig. 2(c)]; a theoretical expression for this relationship is derived below.

**FIG. 2:**
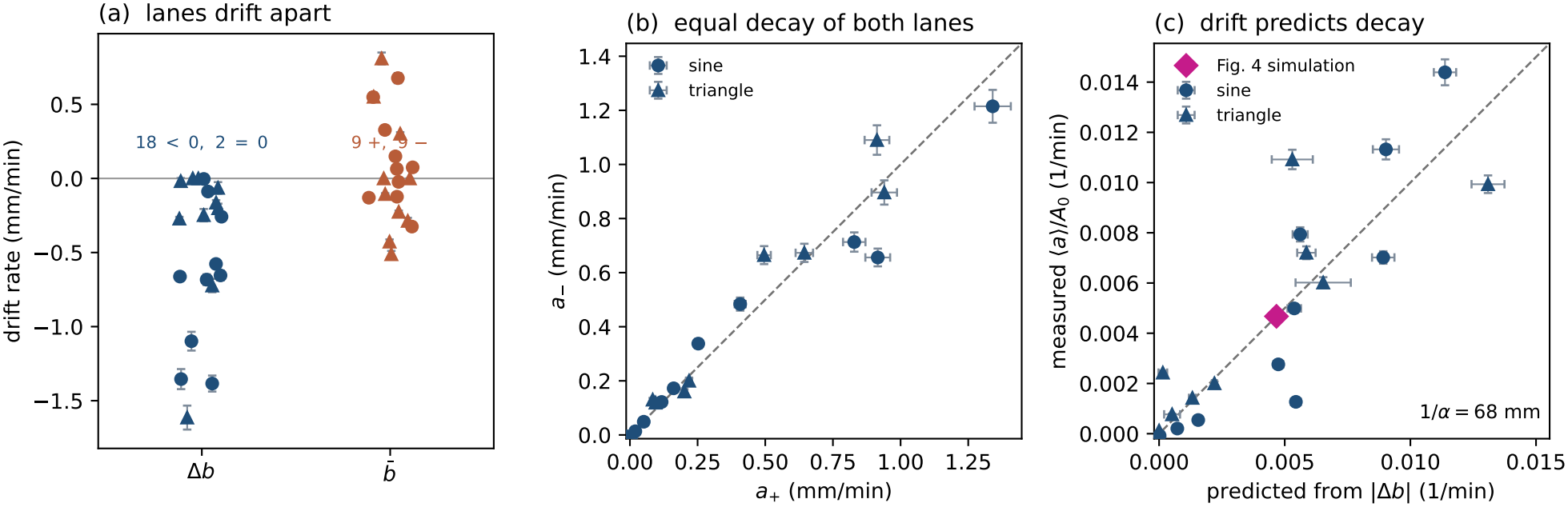
The drift–decay signature across all experiments (circles, sinusoidal; triangles, triangular). Error bars are the standard errors of the linear fits over each experiment’s analysis window. (a) Relative drift Δ*b* = *b*_+_ −*b*_−_ and common-mode drift 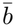 for each experiment. The relative drift has a single sign, corresponding to lanes moving apart along their own directions of travel; the common mode does not. (b) Amplitude-decay rates of the two lanes; dashed, *a*_−_ = *a*_+_. (c) Measured normalized decay rate against the rate predicted from the measured relative drift using Eq. (9), with a single fitted length 1*/α* = 68 mm; dashed, equality. The magenta diamond represents the simulation of Fig. 4, converted into experimental length and time scales. This point is not included in the fit.

### Shortcuts and discrete path selection

At longer times, the character of trail shortening changes. Ants increasingly depart from the continuously deforming lanes by taking locally straighter shortcuts between different portions of the trail [12–14] (SI Appendix, Sec. S12 and Fig. S9). These shortcuts frequently connect the two counter-propagating lanes.

As shortcuts accumulate, the initially sinusoidal or triangular geometry becomes progressively less well defined. Multiple alternative paths coexist, and trail evolution increasingly involves discrete choices between competing routes [6–8, 11], rather than the continuous deformation of two well-defined lanes. Three hours after corridor removal, individual nest–food trajectories are, on average, still 21% longer than the straight segment (12% after mild smoothing), compared with approximately 33% initially (SI Appendix, Sec. S12). Thus, although the mean trail approaches a straight line, individual ants continue to follow longer and variable paths, and, on this time scale, we do not observe convergence to a single optimal trail.

In what follows, we focus on the initial stage of continuous deformation, during which the amplitudes and phase shifts of the two lanes can be measured reliably. We return to shortcut formation at the end of the Results section, where we investigate how the phase drift of the initial stage may facilitate the emergence of shortcuts.

## MINIMAL MICROSCOPIC MODEL

### Testing previous models

We first implemented three previously suggested steering strategies based on spatial sensory comparisons: a fixed turn toward the antenna that reads the stronger signal, gradient maximization [26, 27], and turning in proportion to the instantaneous Weber contrast [18, 21] (Supplemental Material, Sec. S11). Each shortens a wavy trail, but none reproduces the longitudinal drift measured in the experiments (Supplemental Material, Sec. S11 and Fig. S8). This motivated us to generalize Weber-law steering by incorporating memory of the perceived contrast.

### Memory-dependent generalization of Weber-law steering

We introduce a memory-dependent steering model that retains the Weber contrast as its sensory input. Let *S*_*L*_ and *S*_*R*_ denote the pheromone intensities at the left and right antennae (Fig. 3), and define the contrast

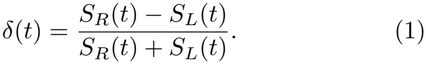

**FIG. 3:**
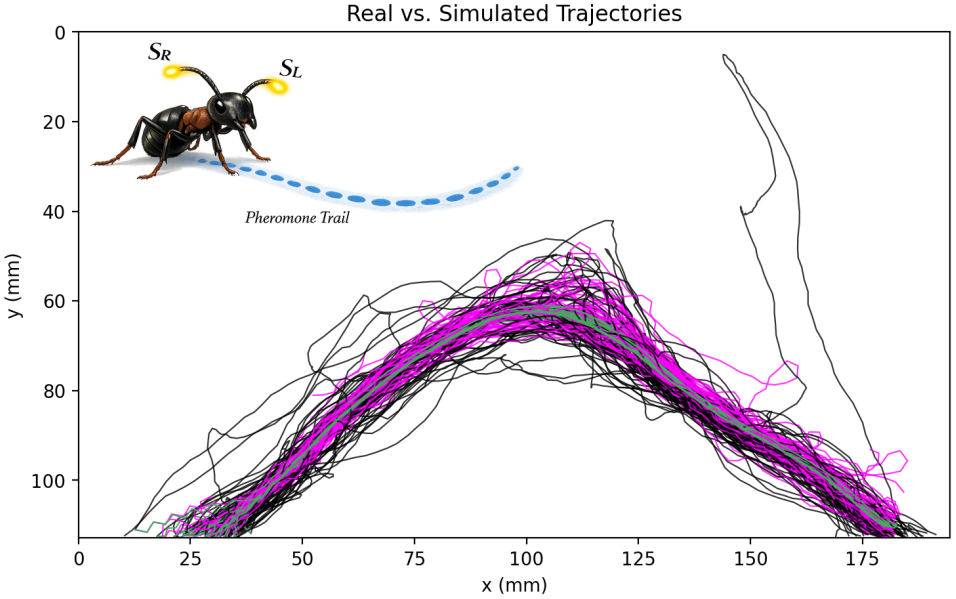
Trajectories on one bend of an experimental trail. For each ant, the pheromone field is reconstructed from the ants that crossed the same region during the preceding minute. The figure shows 61 ants. Each ant was simulated twice, once with heading noise and once without. Black, empirical paths (used to reconstruct the pheromone field); magenta, simulations with heading noise; green, noiseless simulations. Top left: an illustration of an ant sensing the pheromone trail through the antennae, *S*_*L*_ and *S*_*R*_.

Let *δ*_*m*_(*t*) denote the ant’s memory of the contrast signal. We model it as a leaky integrator,

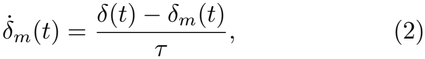

where *τ* sets the memory timescale. When the contrast varies slowly, *δ*_*m*_ closely follows *δ*; when *δ* changes rapidly, *δ*_*m*_ lags behind. The difference *δ* − *δ*_*m*_ is then a smoothed estimate of the *temporal change* in the perceived contrast, and the ant turns in response to that mismatch,

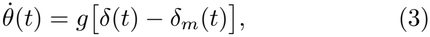

where *g* is a gain parameter. The rule uses only the local contrast and one memory variable, without requiring the ant to scan or estimate curvature. When the perceived contrast is held constant, the turning rate decays exponentially as *e*^−*t/τ*^ as *δ*_*m*_ approaches *δ* (Supplemental Material, Sec. S24). When the contrast changes along the trajectory, the ant turns, correcting deviations from the trail.

If the memory time is very long, *τ → ∞*, the memory does not update and the ant turns in proportion to the contrast itself, 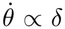, which is an instantaneous Weber-law rule [18]. If the memory time is very short, *τ →* 0, the memory tracks the contrast and the ant turns in proportion to its rate of change,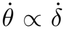. Both limits are derived in Sec. S3 of the Supplemental Material.

Note that this steering rule is not equivalent to a delayed response to the sensed contrast *δ*(*t* − *τ* ). This distinction, as well as the derivation of the discrete-time updates used in the simulations, is discussed in the Supplemental Material (Secs. S2–S4).

### Trail following on short timescales

The lifetime of a pheromone trail sets a natural timescale for our simulations. In *Tapinoma nigerrimum*, the volatile ketones disappear within about ten minutes, after which trail following weakens [28]. The same ketones are present in the *Tapinoma* species studied here [29, 30]. On timescales much shorter than this, we can approximate the guiding pheromone field as stationary and test the steering rule independently of trail rewriting.

To this end, we selected a curved section of an experimental trail. For each ant crossing this section, we reconstructed the pheromone field from the trajectories of ants that had traversed it during the preceding minute. The field is described by the exponential kernel of Supplemental Material, Sec. S22, with a spatial decay length of the order of the antennal separation (Sec. S22). Starting from the measured position and heading of each ant, we simulated her trajectory using Eqs. (2) and (3).

Fig. 3 shows that the model reproduces the observed trajectories. Adding heading noise of *σ* = 0.30 radians per 0.020 s reproduces their spread around the centerline, including excursions in which ants leave the trail and return by tracing loops. The noiseless simulations follow the centerline of these trajectories. These data are not sufficient to determine the gain and memory timescale independently (Supplemental Material, Sec. S19).

### Trail rewriting on long timescales

On timescales comparable to or longer than the pheromone lifetime, the trail must be continually renewed by the ants that follow it. To capture this process, we simulate ants sequentially, with the time between successive simulated ants taken to be of the order of the pheromone lifetime. Each simulated ant thus represents the collective passage of a cohort of real ants during this interval.

For simplicity, we assume that ants deposit pheromone uniformly along their paths, independently of trail curvature, food quality, distance from the food source, or existing pheromone concentration [31–34]. Since the outbound and homebound trails evolve similarly (Fig. 1), we also assume that pheromone deposition is independent of the direction of travel. To approximate the combined effects of evaporation and deposition, the newly deposited trail replaces the one that guided the ant.

Since the noiseless simulations reproduce the mean trajectories of individual ants, we use them here to study the evolution of the mean trail geometry (simulations including noise are presented in Supplemental Material, Sec. S20). For a single sinusoidal lane, successive rewriting steps shift the pattern along the direction of travel while reducing its amplitude. Both vary approximately linearly over many iterations (Fig. 4). A triangular trail exhibits similar dynamics, with the additional smoothing of its corners (Supplemental Material, Fig. S2).

**FIG. 4:**
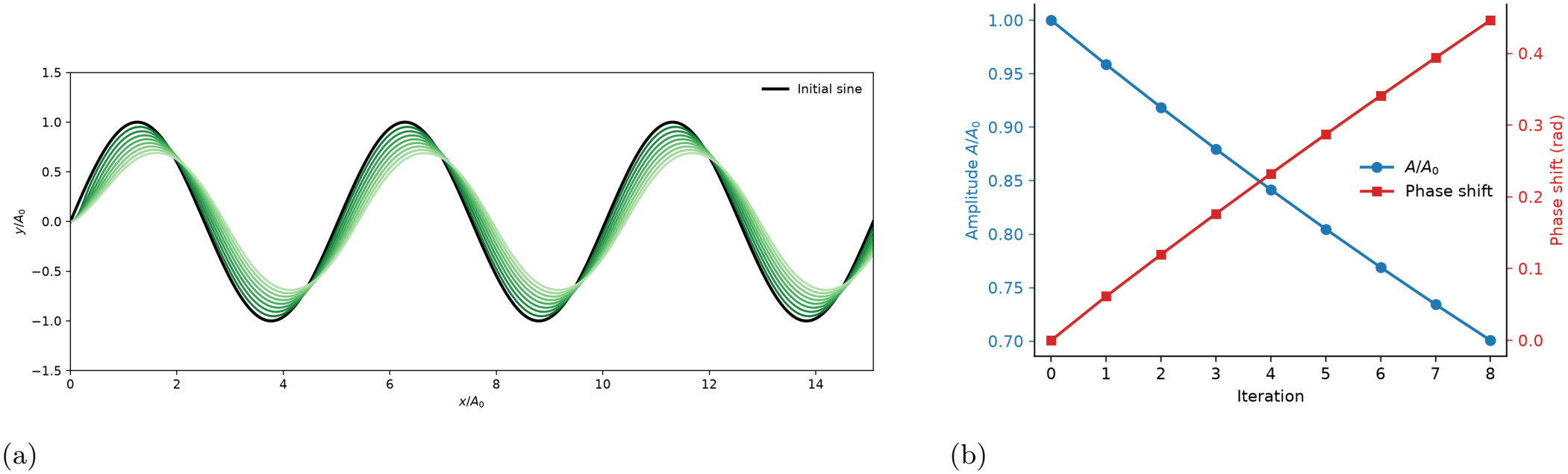
Trail rewriting in the microscopic simulation for a sinusoidal initial condition. (a) Overlay of successive trails: the initial prescribed trail is shown in black, and each later trail is a darker green. Repeated rewriting produces a systematic horizontal shift of the pattern together with a gradual reduction of its amplitude. (b) Normalized amplitude *A/A*_0_ (left axis) and phase shift in radians (right axis), extracted from the simulation. The former decreases while the latter increases approximately linearly over a substantial range of iterations. The exact relation between these two rates yields 1*/α* ≈ 68 mm and a time scale of about 8 minutes per iteration. The corresponding evolution for a triangular initial condition is shown in the Supplemental Material.

Using the drift–decay relation derived below, we can infer the characteristic length 1*/α* from the rates of phase drift and amplitude decay in Fig. 4(b). Matching the simulation wavelength to the mean experimental wavelength of 240 mm yields 1*/α* ≈ 68 mm. The resulting length scale agrees with that inferred from the experimental data using the same expression (68 mm). Although the simulation has no intrinsic timescale, comparing the simulated phase drift with that accumulated experimentally during Regime I yields an estimated rewriting time of approximately 8 minutes. This is comparable to the evaporation timescale of the trail pheromone, lending support to our assumptions regarding trail renewal.

The simulations discussed above describe the dynamics of a single lane. We next ran simulations, where both lanes are modeled simultaneously (Supplemental Material, Sec. S9 and Fig. S5). We find that if the two trails begin with a small separation [Fig. 1(d) - top panel] such that their respective pheromone fields do not fully merge then each lane drifts in the direction of its own traffic (Supplemental Material, Sec. S9 and Fig. S5). This is in agreement with our experimental observations [Fig. 1(d,f)]. In the linear regime the lanes are effectively decoupled: the drift speed stays nearly the same when each ant senses only its own trail (Supplemental Material, Fig. S6).

In the following section, we derive a macroscopic description of this rewriting process and show how amplitude decay and phase drift emerge from the same microscopic steering rule.

## MACROSCOPIC THEORY: THE HEADING EQUATION AND THE DRIFT–DECAY RELATION

### Linearization for the trail heading

The macroscopic description is based on the short-memory limit of Eqs. (2) and (3), in which the ant turns in response to the rate of change of the contrast. Let the trail be parametrized by its arclength *s* measured in the ant’s direction of travel, and let Θ(*s*) be the angle of its tangent [Fig. 5]. The ant’s own heading is *θ*, so the deviation from the trail is *φ* = *θ* − Θ(*s*). Near the trail and for small *φ*, the contrast is approximately proportional to the lateral offset *d*, such that *δ* ≃ −*Cd*, where *C >* 0 is a geometrical constant. Under this approximation, the steering rule yields

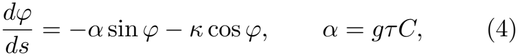

**FIG. 5:**
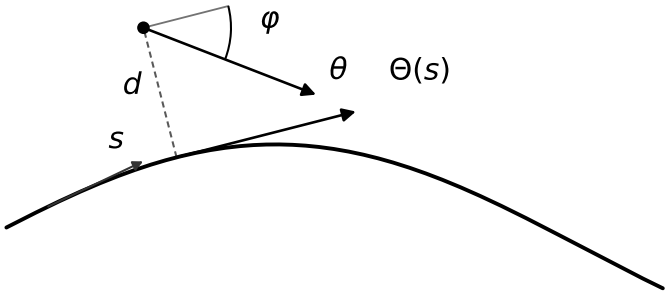
Geometry of the heading. The trail is parametrized by arclength *s* in the direction of travel. Θ(*s*) is the tangent angle, *θ* the ant’s heading, *φ* = *θ* − Θ(*s*) the deviation, and *d* the signed distance from the trail.

where *κ* = Θ^*′*^ is the curvature of the trail (Supplemental Material, Sec. S5). The steps connecting the steering rule to Eq. (4) as well as all other derivations relevant for this section and the next one are provided in the Supplemental Material, Sec. S5. For a small deviation, sin *φ* ≃ *φ* and cos *φ* ≃ 1, Eq. (4) linearizes to

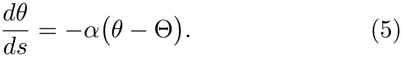

In Eq. (5), 1*/α* characterizes the distance over which the mean heading of a cohort of ants relaxes toward the local direction of the guiding trail. The trail deposited by this cohort is approximated by the path whose heading is *θ*.

Solving Eq. (5) for the new trail heading, as carried out in the Supplemental Material, Sec. S5, gives

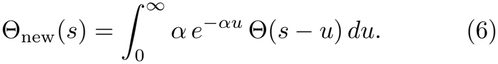

The weight *αe*^−*αu*^ is nonzero only for *u >* 0 and integrates to one, so Θ_new_(*s*) is an average of headings already walked, over a distance of order 1*/α* behind the point *s*. Averaging neighboring headings rounds off changes that occur on a shorter scale, and the deposited trail is therefore a smoothed copy of the one just followed. The average lies entirely behind *s*, rather than symmetrically about it, so a bend is reproduced downstream of where it was, in the direction of travel. That downstream displacement is the shift. An ant walking the other way measures *s* in the opposite direction and therefore shifts its own lane the other way.

### The physical origin of the drift–decay relation

We now use the heading equation to gain physical insight into the drift and decay observed in experiments and microscopic simulations.

As derived in the Supplemental Material, Sec. S5, substituting a heading mode Θ ∝ *e*^*iqs*^ into Eq. (6) multiplies it, at each idealized rewriting step, by the eigenvalue

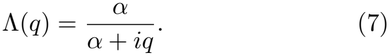

On a gentle wave the heading is proportional to the amplitude, so the same factor multiplies the amplitude of the wave. Its modulus and argument,

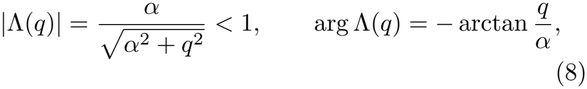

describe, respectively, the reduction in amplitude and the phase shift along the direction of travel. Thus, within this description, drift and decay are not separate mechanisms. They are the argument and the modulus of the same eigenvalue.

Eliminating the rewriting timescale yields a relation between the drift and decay rates (Supplemental Material, Sec. S5). On a gentle trail, *q ≃ k* = 2*π/λ*. For two lanes drifting at equal rates in opposite directions relative to their common-mode motion, this relationship takes the form

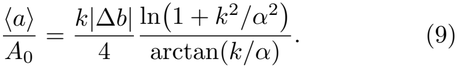

This relation captures the experimental dependence of amplitude decay on relative drift across trail geometries and wavelengths (Fig. 2(c)), with a fitted effective alignment length 1*/α* = 68 mm.

Further physical insight into this coupling can be gained by considering the long-wavelength limit, *k* ≪ *α*. In this limit, successive rewriting steps yield an advection–diffusion equation for the heading (Supplemental Material, Sec. S5) [35],

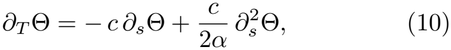

where *c* is the effective pattern speed, distinct from the walking speed of an ant. The advection term carries bends along the direction of travel, while the diffusion term smooths them. Importantly, the effective diffusion coefficient is proportional to the pattern speed.

For a single sinusoidal lane, this equation yields the relation

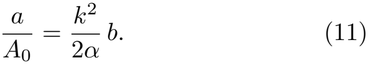

The theory thus explains why the normalized amplitude-decay rate scales with *k*^2^*b* rather than with *b* alone: for a given drift rate, shorter wavelengths decay more rapidly. This wavelength dependence is supported by the experimental data (Supplemental Material, Fig. S4).

## FROM CONTINUOUS TRAIL DEFORMATION TO SHORTCUT FORMATION

So far, we have focused on Regime I, in which the trails gradually straighten while drifting longitudinally in opposite directions. We now ask whether this phase drift, beyond providing a constraint on the microscopic steering mechanism, also plays a role in the emergence of Regime II, when ants begin taking shortcuts between different portions of the trails [Fig. 6(a)].

**FIG. 6:**
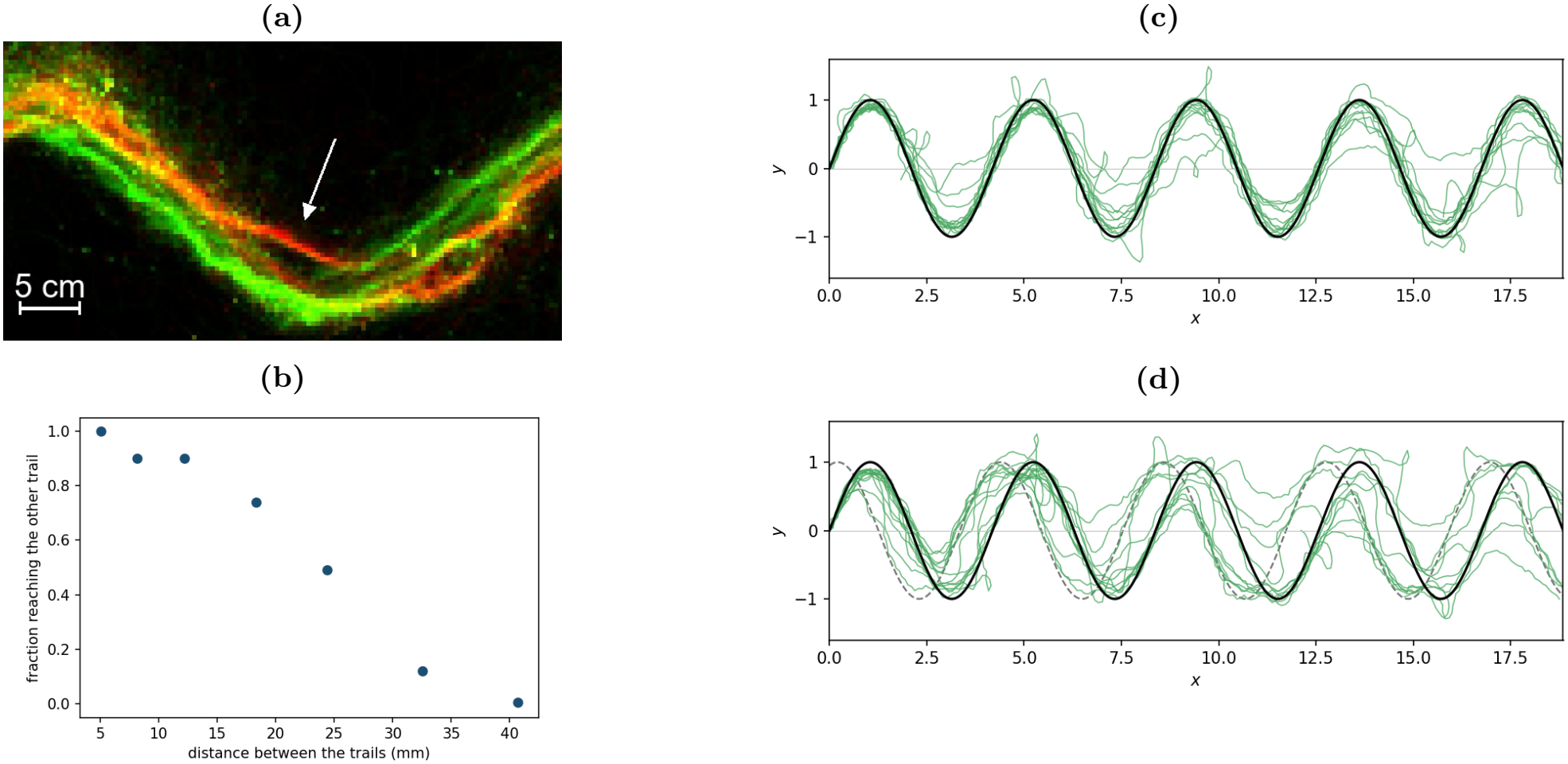
Phase drift facilitates shortcut formation. (a) Experimental occupancy map showing the outward-moving (red) and homebound (green) trails. The arrow indicates a shortcut connecting the two lanes at a location where their relative phase drift has brought them closer together. (b) Fraction of simulated ants reaching a neighboring straight pheromone trail as a function of the distance between two parallel trails. (c,d) Simulated ant trajectories under memory-dependent steering with heading noise, for two sinusoidal trails with relative phase displacements of (c) Δ*x* = 0 and (d) Δ*x* = −0.2*λ*. Black curves indicate the initial trails, and green curves show simulated ant trajectories. The phase displacement increases the accessibility of shortcuts between different portions of the trails.

To investigate this possibility, we simulate memory-dependent steering with the same heading noise that reproduced the spread of individual ant trajectories in Fig. 3. Such fluctuations occasionally cause ants to leave their guiding trail. Unlike instantaneous contrast steering, which rapidly redirects ants toward the trail, memory-dependent steering allows some of these excursions to continue until the ant encounters another section of a pheromone trail, producing a shortcut (Supplemental Material, Sec. S20).

Crucially, the probability of shortcuts depends on the relative positions of the two counter-propagating trails. This is illustrated by simulations of two straight, parallel trails, where the probability of reaching the neighboring trail significantly decreases with their separation [Fig. 6(b)]. For wavy trails, phase drift brings different portions of the two trails closer together, making shortcuts more accessible. In the simulations, even without a phase shift, heading noise occasionally produces shortcuts [Fig. 6(c)]. A relative shift of just 0.1*λ*, however, doubles the shortcut fraction from 0.3% to approximately 0.6%, with larger shifts further increasing this fraction [Fig. 6(d) and Supplemental Material, Sec. S21]. For our experimental wavelengths (12–30 cm), such shifts occur on the centimeter scale, over which shortcut probability varies considerably [Fig. 6(b)]. For much larger waves of similar geometry, the distances between neighboring trail segments may remain too large for shortcuts to occur frequently.

Can the increased probability of shortcuts account for the observed duration of Regime I? The relative phase shift accumulated by the end of this regime is (0.13 ± 0.06)*λ* (mean and standard deviation across the 14 experiments with |Δ*b*| *≥* 0.1 mm min^−1^; Supplemental Material, Sec. S21). Thus, over the experimentally observed duration of Regime I, phase drift is expected to more than double the initial shortcut fraction. Since newly deposited shortcuts can be reinforced by subsequent ants, even a modest increase in their frequency may have a substantial collective effect. The agreement between the simulated and experimentally observed phase shifts supports the hypothesis that continuous trail deformation facilitates the onset of discrete path selection and suggests that this mechanism operates on the appropriate timescale (tens of minutes to about an hour).

## DISCUSSION

Most studies of pheromone-mediated trail shortening have focused on how ants select between alternative routes. Here, we examine how the geometry of an established trail is continuously reshaped by the ants that use it. Surprisingly, this process involves more than a gradual reduction in curvature: the two counter-propagating lanes drift longitudinally in opposite directions as their amplitudes decrease. The robustness of these two effects across initial trail shapes and wavelengths suggests that they reflect a general mechanism of trail rewriting rather than a response to a particular geometry.

The observed phase drift provides an important constraint on the underlying steering mechanism. While the instantaneous steering rules we tested can shorten a trail, they do not reproduce the observed longitudinal drift. Introducing memory into Weber-law steering changes these dynamics: in our model, an ant follows a path that is both shifted along its direction of travel and reduced in amplitude.

The two limiting cases of our steering rule connect it to previous work on chemical sensing and trail following. In the long-memory limit, the rule reduces to the instantaneous Weber-law response measured in individual argentine ants [18]. In the short-memory limit, the ant responds to the temporal derivative of the antennal contrast. Temporal sensing is familiar from bacterial chemotaxis, where *E. coli* detects spatial gradients by comparing chemical concentrations over time [22–24]. In our proposed steering rule, however, temporal comparison is applied to a signal that is itself a spatial comparison. Analogous to the material derivative in fluid mechanics [35], this derivative is evaluated along the trajectory of a moving individual and thus carries information about the spatial structure of the surrounding field. Under the geometric approximations used here, steering by this derivative provides a sensory mechanism for the heading alignment underlying classical explanations of ant trail straightening [13, 15]. Our proposed rule thus generalizes instantaneous Weber-law steering rather than replacing it. Although our experiments on *Tapinoma israele* do not determine the value of *τ*, the short-memory limit captures the observed coupling between drift and amplitude decay. Different ant species, or even individuals of the same species engaged in different behavioral tasks (e.g., trail following versus exploration), may operate at different values of *τ* within the same sensory framework.

Recent theoretical work has addressed stigmergic trail optimization from the perspective of optimal control theory, combining local pheromone-guided steering with a corrective term derived from a global objective of minimizing traversal time [21]. Our work approaches the same problem from a complementary direction, using the experimentally observed evolution of trail geometry to constrain the underlying sensory mechanism. Together, these approaches illustrate how individual steering rules, coupled with the continuous renewal of a shared pheromone field, can give rise to collective trail optimization.

Although heading noise is important for reproducing individual ant trajectories, its effects on collective trail evolution are reduced by averaging over many ants. Indeed, when the noisy trajectory of a single simulated ant becomes the guiding trail for the next ant, fluctuations accumulate over successive rewriting steps and the trail rapidly loses its coherent shape (Supplemental Material, Sec. S20). In the experiments, however, the pheromone field reflects the passage of many ants over the lifetime of the pheromone. Averaging over their trajectories suppresses individual fluctuations while preserving systematic drift and amplitude decay. This motivates our use of a single noiseless trajectory to represent the collective rewriting of the trail by a cohort of ants.

The quantitative relationship between phase drift and amplitude decay provides further support for the proposed steering rule. In our analytical description, these two seemingly distinct macroscopic phenomena emerge from the same microscopic mechanism, leading to a prediction that relates their rates through a single characteristic length. Remarkably, this relationship holds across experiments despite substantial variability in the measured drift and decay rates. Environmental factors, such as air currents, may contribute to the common displacement of the two lanes, while other factors, such as temperature and humidity, may affect pheromone dynamics more generally. Nevertheless, the relationship between relative drift and amplitude decay remains robust. Fitting this relationship yields an effective characteristic length of approximately 7 cm. Importantly, this effective alignment length is inferred from collective trail rewriting and need not coincide with the alignment length of an individual ant.

In addition to accompanying the gradual straightening of the trails, phase drift may accelerate trail shortening by promoting the discovery of shortcuts. In our model, memory changes the way ants respond to fluctuations in heading: whereas instantaneous contrast steering tends to redirect an ant toward its guiding trail, the memory-dependent response allows some excursions to extend far enough to reach another portion of the trail. As the two lanes drift out of phase, portions of the neighboring trail become more accessible, increasing the likelihood of such shortcuts. The estimated timescale over which this effect becomes appreciable is comparable to the experimentally observed duration of the initial stage of continuous deformation. Once discovered, shortcuts can be reinforced through established mechanisms of pheromone-mediated path selection [6, 7]. Our results thus suggest a connection between continuous trail deformation and discrete path selection, although other mechanisms may also contribute to the transition between them.

Despite the considerable shortening observed in our experiments, the ants do not converge to a single straight trail connecting nest and food [15]. This raises the possibility that the remarkable straightness of natural ant trails depends not only on collective trail shortening but also on the navigational abilities of the individuals that initially establish them. Desert ants, for example, use path integration to return directly to their nest after following tortuous foraging paths [36]. Individual navigation may thus provide a relatively straight initial trail that is subsequently refined through collective use.

The applicability of our mechanism to natural trails depends on the spatial organization of ant traffic. In our model, a minimal initial separation of the two traffic directions is essential for the emergence of relative drift, and the two pheromone trails must remain distinguishable to the ants. Since outbound and homebound ants also segregate on natural trails [25], a similar mechanism may operate outside the experimental setting. Another consideration concerns the validity of our analytical approximations. Although the imposed trails are considerably steeper than assumed by the small-slope theory, particularly in the case of triangular waves, the predicted relationship between drift and decay holds across both geometries. This suggests that the coupling between these two processes is robust beyond the strict limits of the analytical approximations.

A distinctive aspect of our approach is that we use collective dynamics to probe individual sensory mechanisms. While different microscopic steering rules can lead to trail shortening, longitudinal phase drift provides an additional observable with which to constrain these rules. A limitation of this approach is that different microscopic parameters may compensate for one another, producing similar collective dynamics. In particular, our data do not allow us to independently determine the memory timescale *τ* . Furthermore, although our proposed steering rule accounts for the observed dynamics, we cannot exclude the possibility that other microscopic rules could produce similar collective behavior. Resolving these questions requires complementary measurements at the individual level, for example, measuring the turning response of an ant to controlled temporal variations in antennal contrast.

More generally, controlled geometric perturbations may provide a means of probing individual decision-making in systems where individuals collectively modify the environmental fields that guide their behavior.

## ACKNOWLEDGMENTS

We would like to thank Davide Luzzati and Tom Dror for their help in experiments and simulations. We further thank Guy Han and Yuri Burnishev for technical help. This work was supported by the Israel Science Foundation (ISF) grant number 2705/25.

## Notes

### Competing Interest Statement

The authors have declared no competing interest.

