## Supplemental Information for "Memory-dependent steering explains lane drift and path shortening in ant trails"

### Supplemental Material for
### Memory-dependent steering explains lane drift and path shortening in ant trails

This Supplemental Material is a single, self-contained document. It collects the experimental details, full datasets, derivations, and additional simulations that support the main text. Every supplementary examination of the model, the data, and the limits of the theory appears here.

#### S1. INITIALIZATION OF PRESCRIBED TRAIL GEOMETRIES

Here we show representative examples of the two initial geometries we have worked with: sinusoidal and triangular.

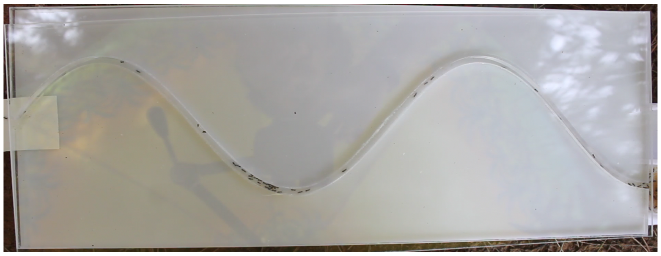

(a) Sinusoidal corridor

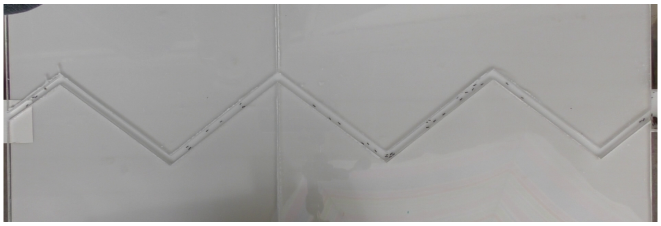

(b) Triangular corridor

FIG. S1: Initialization of the pheromone trail using a temporary Perspex corridor. Ants walk between the nest (left) and the food source (right), imprinting an initial trail whose centerline follows a prescribed sinusoidal (top) or triangular (bottom) shape.

#### S2. DERIVATION OF THE DISCRETE-TIME MEMORY PARAMETER

Here we derive the discrete-time memory update used in the simulations from the continuous-time leaky integrator of the main text,

$$\dot{\delta}_m(t) = \frac{\delta(t) - \delta_m(t)}{\tau}. \tag{S1}$$

Let $t_n$ denote discrete times with uniform spacing $dt = t_{n+1} - t_n$, and write $\delta^n = \delta(t_n)$ and $\delta_m^n = \delta_m(t_n)$.

At step $n$ the sampled contrast and the sampled memory are $\delta^n$ and $\delta_m^n$. Replacing the derivative in Eq. (S1) by the change over the following timestep gives

$$\frac{\delta_m^{n+1} - \delta_m^n}{dt} = \frac{\delta^n - \delta_m^n}{\tau}. \tag{S2}$$

Solving for the memory at the next step gives

$$\delta_m^{n+1} = \left(1 - \frac{dt}{\tau}\right) \delta_m^n + \frac{dt}{\tau}\, \delta^n = (1 - \eta)\, \delta_m^n + \eta\, \delta^n, \tag{S3}$$

where $\eta = dt/\tau$. This is the discrete-time memory update used in the simulations. The weight on the stored memory is positive for every timestep used below, all of which satisfy $dt < \tau$.

#### S3. LIMITING CASES: RECOVERY OF INSTANTANEOUS WEBER STEERING AND THE $\dot{\delta}$ REGIME

Equations (S1) and (S4) of the main text contain a single parameter $\tau$ that links two limiting steering rules. For convenience we restate the steering law,

$$\dot{\theta}(t) = g\big[\delta(t) - \delta_m(t)\big], \tag{S4}$$

and the discrete form used in the simulations,

$$\theta^{n+1} = \theta^n + g\big(\delta^n - \delta_m^n\big)\, dt. \tag{S5}$$

##### S3.1. The limit $\tau \to \infty$

When $\tau \to \infty$, Eq. (S1) gives $\dot{\delta}_m = 0$, so

$$\delta_m(t) = \delta_m(0) \qquad \text{for all } t. \tag{S6}$$

Memory never updates: infinite memory-formation time is the same as having no memory at all. With the initial condition $\delta_m(0) = 0$ used when ants begin on a freshly imprinted trail, Eq. (S4) becomes

$$\dot{\theta}(t) = g\, \delta(t), \tag{S7}$$

which is instantaneous steering proportional to the Weber contrast [1]. Turning is set by the static trail geometry alone.

The discrete update (S3) gives the same result: $\eta = dt/\tau \to 0$, so $\delta_m^{n+1} = \delta_m^n$, and with $\delta_m^0 = 0$ the steering rule (S5) is again $\dot{\theta} \propto \delta$.

##### S3.2. The limit $\tau \to 0$

When $\tau \to 0$, the memory variable tracks the sensed contrast instantaneously:

$$\delta_m(t) = \delta(t). \tag{S8}$$

Rearranging Eq. (S1) gives the exact identity

$$\delta(t) - \delta_m(t) = \tau\,\dot{\delta}_m(t), \tag{S9}$$

so Eq. (S4) is equivalent to

$$\dot{\theta}(t) = g\,\tau\,\dot{\delta}_m(t). \tag{S10}$$

In the $\tau \to 0$ limit with instant tracking, $\dot{\delta}_m = \dot{\delta}$, and therefore

$$\dot{\theta}(t) = g\,\tau\,\dot{\delta}(t). \tag{S11}$$

##### S3.3. Summary

The same equations seamlessly connect the two limits with one continuous time parameter:

- $\tau \to \infty$: $\delta_m = \delta_m(0) = 0 \Rightarrow \dot{\theta} = g\,\delta$ (instantaneous Weber contrast; geometry only).
- $\tau \to 0$: $\delta_m = \delta \Rightarrow \dot{\theta} = g\,\tau\,\dot{\delta}$ (contrast dynamics).

Finite $\tau$ interpolates between them and is the regime of the rewriting experiments. Those limits compare $\tau$ with the time to walk about one wavelength, $\lambda/v$, not with the numerical timestep.

#### S4. WHY THE MODEL IS NOT EQUIVALENT TO DELAYED SENSING

It is sometimes suggested that $\dot{\theta} \propto \delta - \delta_m$ is the same as delayed steering proportional to the Weber contrast,

$$\dot{\theta} = g\,\delta(t - \tau_d), \tag{S12}$$

where $\tau_d$ is a sensory delay. It is not.

The ant always senses the *current* contrast $\delta(t)$ and turns according to the mismatch $\delta(t) - \delta_m(t)$ with an internal reference $\delta_m(t)$ governed by Eq. (S1). It does not turn toward an old input $\delta(t - \tau_d)$.

##### S4.1. Expansions at small delay and small memory timescale

Expand the delayed signal to first order in $\tau_d$,

$$\delta(t - \tau_d) = \delta(t) - \tau_d\,\dot{\delta}(t) + O(\tau_d^2). \tag{S13}$$

Substituting into Eq. (S12) gives

$$\dot{\theta}(t) = g\,\delta(t) - g\,\tau_d\,\dot{\delta}(t) + O(\tau_d^2). \tag{S14}$$

The first term is proportional to the *instantaneous* contrast $\delta(t)$.

For our model, expand the memory variable at small $\tau$. To first order in $\tau$,

$$\delta_m(t) = \delta(t) - \tau\,\dot{\delta}(t) + O(\tau^2), \tag{S15}$$

so that

$$\delta(t) - \delta_m(t) = \tau\,\dot{\delta}(t) + O(\tau^2). \tag{S16}$$

Equivalently, Eq. (S15) follows from substituting Eq. (S16) into the exact identity $\delta - \delta_m = \tau\dot{\delta}_m$ [Eq. (S9)] and noting that $\dot{\delta}_m = \dot{\delta} + O(\tau)$. Substituting Eq. (S16) into Eq. (S4) gives

$$\dot{\theta}(t) = g\,\tau\,\dot{\delta}(t) + O(\tau^2). \tag{S17}$$

There is no $\delta(t)$ term at this order.

Comparing Eqs. (S14) and (S17), the two rules differ already in their first two terms:

$$\dot{\theta}_{\text{delay}} = g\,\delta - g\,\tau_d\,\dot{\delta} + \cdots, \qquad \dot{\theta}_{\text{memory}} = g\,\tau\,\dot{\delta} + \cdots. \tag{S18}$$

The delayed rule retains a bare $\delta$ contribution; the memory-based rule does not. The two expansions cannot be made identical by any redefinition of $g$, $\tau$, and $\tau_d$.

##### S4.2. Constant contrast

If $\delta(t) = \delta_0$ is constant, Eq. (S14) gives $\dot{\theta} = g\,\delta_0 \neq 0$. For our model, $\dot{\delta}_m = (\delta_0 - \delta_m)/\tau$ drives $\delta_m \to \delta_0$, so $\delta - \delta_m \to 0$ and $\dot{\theta} \to 0$. Delayed steering keeps turning on a uniform trail; memory-based steering stops once the reference has adapted.

#### S5. FROM THE DISCRETE REWRITING MAP TO THE CONTINUUM PDE

##### S5.1. Derivation in angles

The main text writes the trail through its tangent angle. This subsection derives those equations from the steering rule. The Cartesian reduction follows afterwards.

In the short-memory limit, Sec. S3 gives $\dot{\theta} = g\tau\,\dot{\delta}$. The trail is parametrized by arclength $s$ in the direction of travel, with tangent angle $\Theta(s)$ and curvature $\kappa = \Theta'$. The ant walks at speed $v$, with heading $\theta$, at a signed distance $d$ from the trail. Its deviation from the local tangent is $\varphi = \theta - \Theta(s)$. To leading order in $\kappa d$, the kinematics of staying with the curve are

$$\dot{d} = v \sin\varphi, \qquad \dot{\varphi} = \dot{\theta} - \kappa v \cos\varphi. \tag{S19}$$

Near the trail and for small $\varphi$ (i.e. the ant is approximately parallel to the trail) the contrast is proportional to that distance, with the sign chosen so that an offset produces a restoring turn, $\delta \simeq -Cd$ and $C > 0$. Then $\dot{\delta} \simeq -C\dot{d} = -Cv\sin\varphi$, and the short-memory turn is

$$\dot{\theta} = -\alpha v \sin\varphi, \qquad \alpha = g\tau C. \tag{S20}$$

Substitution into Eq. (S19) gives $\dot{\varphi} = -\alpha v\sin\varphi - \kappa v\cos\varphi$. Dividing by $v$ writes the derivative with respect to distance walked. While the ant remains close to the trail that distance and the arclength $s$ differ only by the higher-order factor $\cos\varphi/(1 - \kappa d)$, so

$$\frac{d\varphi}{ds} = -\alpha\sin\varphi - \kappa\cos\varphi, \tag{S21}$$

which is the heading equation of the main text.

For a small angular error, $\sin\varphi \simeq \varphi$ and $\cos\varphi \simeq 1$. The definition $\varphi = \theta - \Theta$ then gives $d\varphi/ds = d\theta/ds - \kappa$, and the curvature terms in Eq. (S21) cancel:

$$\frac{d\theta}{ds} = -\alpha\big(\theta - \Theta(s)\big). \tag{S22}$$

This is a linear equation for $\theta$. The integrating factor is $e^{\alpha s}$,

$$\frac{d}{ds}\big(\theta\, e^{\alpha s}\big) = \alpha\,\Theta(s)\, e^{\alpha s}. \tag{S23}$$

Integrate from a remote point $s_0$ up to $s$ and send $s_0 \to -\infty$. The boundary term $\theta(s_0)e^{\alpha s_0}$ vanishes for any bounded heading, and

$$\theta(s) = \int_{-\infty}^{s} \alpha\, e^{-\alpha(s-s')}\,\Theta(s')\,ds'. \tag{S24}$$

The change of variable $u = s - s'$ runs from 0 to $\infty$. The trail deposited by the ant is the path whose heading is this $\theta$, so

$$\Theta_{\text{new}}(s) = \int_0^{\infty} \alpha\, e^{-\alpha u}\,\Theta(s-u)\,du. \tag{S25}$$

This is the averaging integral for $\Theta_{\text{new}}(s)$ in the main text. The kernel $\alpha e^{-\alpha u}$ has unit weight and is supported on $u > 0$, so the new heading is an average of the trail heading over the preceding distance $1/\alpha$.

A Fourier mode makes the same integral explicit. Set $\Theta(s) = e^{iqs}$. Then $\Theta(s-u) = e^{iqs}e^{-iqu}$, and

$$\int_0^{\infty} \alpha\, e^{-\alpha u}\, e^{-iqu}\,du = \frac{\alpha}{\alpha + iq}. \tag{S26}$$

Each rewriting therefore multiplies the mode by the eigenvalue $\Lambda(q) = \alpha/(\alpha + iq)$ of the main text. Its modulus $|\Lambda| = \alpha/\sqrt{\alpha^2 + q^2}$ is the factor by which the amplitude of the mode decays, and its argument $-\arctan(q/\alpha)$ is the phase by which the mode is shifted along the direction of travel.

##### S5.2. Continuum equation for the heading

The eigenvalue acts once per rewriting. Let one rewriting occupy a time $\Delta T$, and write $T = N\Delta T$. A heading mode then obeys

$$\hat{\Theta}(q, T + \Delta T) = \Lambda(q)\,\hat{\Theta}(q, T). \tag{S27}$$

In continuous time this is

$$\partial_T\hat{\Theta}(q, T) = \mu(q)\,\hat{\Theta}(q, T), \qquad \mu(q) = \frac{1}{\Delta T}\ln\Lambda(q). \tag{S28}$$

For a long wave, $q/\alpha \ll 1$,

$$\ln\Lambda(q) = -\ln\left(1 + \frac{iq}{\alpha}\right) = -\frac{iq}{\alpha} - \frac{q^2}{2\alpha^2} + O\left(\left(\frac{q}{\alpha}\right)^3\right), \tag{S29}$$

and therefore

$$\mu(q) \simeq -\frac{iq}{\alpha\,\Delta T} - \frac{q^2}{2\alpha^2\,\Delta T}. \tag{S30}$$

On the mode $e^{iqs}$, the derivative $\partial_s$ multiplies by $iq$ and $\partial_{ss}$ multiplies by $-q^2$. The generator above is therefore the real-space equation

$$\partial_T\Theta(s, T) = -\frac{1}{\alpha\,\Delta T}\,\partial_s\Theta(s, T) + \frac{1}{2\alpha^2\,\Delta T}\,\partial_{ss}\Theta(s, T). \tag{S31}$$

With the pattern speed $c = 1/(\alpha\,\Delta T)$, this is the heading equation of the main text,

$$\partial_T\Theta = -c\,\partial_s\Theta + \frac{c}{2\alpha}\,\partial_{ss}\Theta. \tag{S32}$$

The first term carries a bend along the direction of travel at speed $c$. The second term smooths it.

##### S5.3. Small-slope reduction for $y(x)$

The same rewriting can be written for a gently sloping trail as a graph $y(x)$. For a gentle trail the heading and the slope are the same quantity, so the multiplier obtained below is the same eigenvalue.

Let $y(x)$ denote the centerline of a smooth trail with $|y_x| \ll 1$, and consider an ant moving near that centerline with a small heading angle $\theta$. To leading order, the contrast may be written as

$$\delta \approx -C\big[y(x) - y_{\text{trail}}(x)\big], \tag{S33}$$

where $y_{\text{trail}}(x)$ is the guiding trail and $C > 0$ depends on the antenna separation and the transverse pheromone profile. The sign is chosen so that the turn restores the ant to the trail, as in the angle derivation above.

In the short-memory limit, Sec. S3 gives $\delta - \delta_m \approx \tau\,\dot{\delta}$. Substituting Eq. (S33) and using $x \approx vt$ gives

$$\dot{\theta} \approx -g\tau C\,v\,\frac{d}{dx}\big[y(x) - y_{\text{trail}}(x)\big]. \tag{S34}$$

For small angles, $\theta \simeq y_x$ and $\dot{\theta} \simeq v\, y_{xx}$. Here $y_x = \partial y/\partial x$ is the slope of the centerline and $y_{xx} = \partial^2 y/\partial x^2$ is the rate at which that slope changes along the trail. This gives the linear relation

$$y_{xx} + \alpha\, y_x = \alpha\, y'_{\text{trail}}(x), \qquad \alpha = g\tau C. \tag{S35}$$

Equation (S35) maps a guiding trail to the trail marked by the ants that follow it. Denoting by $y(x, N)$ the trail after the $N$th coarse-grained rewriting step, and by $y(x, N-1)$ the trail that guided it, the mapping is

$$\partial_{xx} y(x, N) + \alpha\, \partial_x y(x, N) = \alpha\, \partial_x y(x, N-1), \qquad \alpha = g\tau C. \tag{S36}$$

##### S5.4. Diagonalization in Fourier space

It is convenient to work with the slope field

$$u(x, N) \equiv \partial_x y(x, N). \tag{S37}$$

Substituting $u = \partial_x y$ into Eq. (S36) gives

$$\partial_x u(x, N) + \alpha\, u(x, N) = \alpha\, u(x, N-1). \tag{S38}$$

Expanding $u$ in Fourier modes,

$$u(x, N) = \int \hat{u}(k, N)\, e^{ikx}\, \frac{dk}{2\pi}, \tag{S39}$$

and substituting into Eq. (S38) yields a mode-by-mode recurrence

$$\begin{aligned} (ik + \alpha)\, \hat{u}(k, N) &= \alpha\, \hat{u}(k, N-1), \\ \Rightarrow \hat{u}(k, N) &= \lambda(k)\, \hat{u}(k, N-1), \end{aligned} \tag{S40}$$

with multiplier

$$\lambda(k) = \frac{\alpha}{\alpha + ik}. \tag{S41}$$

Thus the macroscopic rewriting operator is diagonal in Fourier space: each spatial mode evolves independently by multiplication with $\lambda(k)$ per coarse-grained step.

Writing $\lambda(k)$ in polar form makes its meaning transparent,

$$\begin{aligned} &\lambda(k) = |\lambda(k)|\, e^{i\varphi(k)}, \\ &|\lambda(k)| = \frac{\alpha}{\sqrt{\alpha^2 + k^2}}, \qquad \varphi(k) = -\arctan\left(\frac{k}{\alpha}\right). \end{aligned} \tag{S42}$$

The magnitude $|\lambda(k)| < 1$ implies decay of mode amplitude, while the phase $\varphi(k)$ implies a systematic shift of the pattern along $x$ per rewriting step.

##### S5.5. Continuum limit in rewriting time

We introduce a continuous rewriting-time variable $T$ by letting each coarse-grained step correspond to an interval $\Delta T$ in the experimental time during which many ants traverse the trail:

$$T = N\, \Delta T. \tag{S43}$$

Assuming that the rewriting dynamics are slow on the scale of $\Delta T$, we may write for each Fourier mode

$$\hat{u}(k, T + \Delta T) = \lambda(k)\, \hat{u}(k, T). \tag{S44}$$

In the continuum limit

$$\partial_T \hat{u}(k, T) = \mu(k)\, \hat{u}(k, T), \qquad \mu(k) \equiv \frac{1}{\Delta T} \ln \lambda(k). \tag{S45}$$

Using Eq. (S42), $\mu(k)$ separates into real (decay) and imaginary (drift) parts:

$$\mu(k) = \frac{1}{\Delta T} \ln |\lambda(k)| + \frac{i}{\Delta T}\, \varphi(k). \tag{S46}$$

Therefore the exact continuum-time solution for each mode is

$$\hat{u}(k, T) = \hat{u}(k, 0)\, \exp\left[\frac{T}{\Delta T} \ln |\lambda(k)| + i\, \frac{T}{\Delta T} \varphi(k)\right]. \tag{S47}$$

The *drift rate* and *decay rate* associated with a spatial mode $k$ are

$$\omega(k) \equiv -\operatorname{Im} \mu(k) = -\frac{1}{\Delta T}\, \varphi(k) = \frac{1}{\Delta T} \arctan\left(\frac{k}{\alpha}\right), \tag{S48}$$

$$\gamma(k) \equiv -\operatorname{Re} \mu(k) = -\frac{1}{\Delta T} \ln |\lambda(k)| = \frac{1}{2\Delta T} \ln\left(1 + \frac{k^2}{\alpha^2}\right). \tag{S49}$$

The sign convention is chosen so that $\gamma(k) > 0$ corresponds to decay.

The spatial drift rate of the trail is $b = \omega(k)/k$, and the fractional amplitude-decay rate of the mode is $a/A_0 = \gamma(k)$. These are the exact rates

$$b = \frac{1}{k\, \Delta T} \arctan \frac{k}{\alpha}, \qquad \frac{a}{A_0} = \frac{1}{2\Delta T} \ln\left(1 + \frac{k^2}{\alpha^2}\right). \tag{S50}$$

In the long-wavelength regime $k/\alpha \ll 1$ relevant to smoothly varying trails, these rates simplify to leading order:

$$\omega(k) \simeq \frac{k}{\alpha\, \Delta T}, \qquad \gamma(k) \simeq \frac{k^2}{2\alpha^2\, \Delta T}. \tag{S51}$$

##### S5.6. Derivation of the continuum generator $\mu(k)$

We now derive the expression

$$\mu(k) = \frac{1}{\Delta T} \ln \lambda(k), \tag{S52}$$

which relates the discrete rewriting operator to its continuum-time generator.

The starting point is the discrete-time evolution of a single Fourier mode of the slope field,

$$\hat{u}(k, T + \Delta T) = \lambda(k)\, \hat{u}(k, T), \tag{S53}$$

where $\Delta T$ is a coarse-grained time interval corresponding to the average effect of many ant passages. Iterating Eq. (S53) over $n$ steps yields

$$\hat{u}(k, n\Delta T) = \lambda(k)^n \, \hat{u}(k, 0). \tag{S54}$$

Writing the multiplicative factor in exponential form gives

$$\lambda(k)^n = \exp\bigl(n \ln \lambda(k)\bigr). \tag{S55}$$

Since $T = n\Delta T$, Eq. (S54) may be rewritten as

$$\hat{u}(k, T) = \exp\left(\frac{T}{\Delta T} \ln \lambda(k)\right) \hat{u}(k, 0). \tag{S56}$$

Equation (S56) is exact and expresses the discrete evolution in continuous-time form. Comparing it with the general solution of a linear differential equation,

$$\partial_T \hat{u}(k, T) = \mu(k)\, \hat{u}(k, T) \quad \Rightarrow \quad \hat{u}(k, T) = e^{\mu(k)T} \hat{u}(k, 0), \tag{S57}$$

immediately identifies the generator $\mu(k)$ as

$$\mu(k) = \frac{1}{\Delta T} \ln \lambda(k), \tag{S58}$$

which is Eq. (S52).

No approximation is involved in this identification. Approximations enter only later, when $\ln \lambda(k)$ is expanded for long wavelengths ($k/\alpha \ll 1$) to obtain explicit expressions for drift and decay rates.

##### S5.7. Real-space continuum equation

To obtain a closed PDE in real space, we return from Fourier space to the slope field $u(x, T)$ (recall $u = \partial_x y$) by using the standard correspondences $ik \mapsto \partial_x$ and $-k^2 \mapsto \partial_{xx}$. In the long-wavelength approximation,

$$\mu(k) \simeq -\gamma(k) - i\,\omega(k) \simeq -\frac{k^2}{2\alpha^2\,\Delta T} - i\,\frac{k}{\alpha\,\Delta T}, \tag{S59}$$

so

$$\partial_T \hat{u}(k, T) \simeq \left(-\frac{k^2}{2\alpha^2\,\Delta T} - i\,\frac{k}{\alpha\,\Delta T}\right) \hat{u}(k, T). \tag{S60}$$

Transforming back to real space yields an advection–diffusion equation for $u$:

$$\partial_T u(x, T) = -\frac{1}{\alpha\,\Delta T}\, \partial_x u(x, T) + \frac{1}{2\alpha^2\,\Delta T}\, \partial_{xx} u(x, T). \tag{S61}$$

Integrating once with respect to $x$ and using $u = \partial_x y$ gives

$$\partial_T y(x, T) = -\frac{1}{\alpha\,\Delta T}\, \partial_x y(x, T) + \frac{1}{2\alpha^2\,\Delta T}\, \partial_{xx} y(x, T) + c_0(T), \tag{S62}$$

where $c_0(T)$ is an $x$-independent offset reflecting the freedom to choose the vertical reference for $y$. Fixing this reference (e.g. by imposing zero mean height over the observation window) sets $c_0(T) = 0$.

Finally, introducing the effective drift speed

$$c \equiv \frac{1}{\alpha\,\Delta T}, \tag{S63}$$

the corresponding continuum equation for the centerline is

$$\partial_T y = -\,c\,\partial_x y + \frac{c}{2\alpha}\, \partial_{xx} y. \tag{S64}$$

The parameter $c$ has dimensions of velocity and sets the macroscopic drift rate of trail features under repeated rewriting. The length scale $1/\alpha$ characterizes the typical spatial displacement associated with a single rewriting step, while $\Delta T$ is the experimental time corresponding to one coarse-grained update. Importantly, $c$ is not the walking speed of an individual ant, but an emergent drift speed of the evolving trail profile.

#### S6. MEASURED SLOPES AND THE DRIFT–DECAY RELATION

The macroscopic single-mode solution of the main text is

$$y(x, T) = A_0\, e^{-\gamma(k)T} \sin\bigl(kx - \omega(k)T\bigr), \tag{S65}$$

which predicts

$$\Delta x(T) = \frac{\omega(k)}{k}\, T, \qquad A(T) = A_0\, e^{-\gamma(k)T}. \tag{S66}$$

Identifying the measured shift slope $b$ and the logarithmic decay rate therefore gives the exact relations

$$b = \frac{\omega(k)}{k} = \frac{1}{k\,\Delta T} \arctan\left(\frac{k}{\alpha}\right), \tag{S67}$$

and

$$-\frac{d}{dT} \ln A(T) = \gamma(k) = \frac{1}{2\Delta T} \ln\left(1 + \frac{k^2}{\alpha^2}\right). \tag{S68}$$

Within the overlap regime the decay is sufficiently weak that the exponential may be linearized,

$$A(T) = A_0 e^{-\gamma T} \simeq A_0(1 - \gamma T), \qquad \gamma T \ll 1, \tag{S69}$$

so that the measured amplitude slope satisfies $a \simeq A_0\gamma(k)$. Using $c = 1/(\alpha\Delta T)$, the exact relations may be rewritten as

$$b = \frac{c\alpha}{k} \arctan\left(\frac{k}{\alpha}\right), \qquad \frac{a}{A_0} = \frac{c\alpha}{2} \ln\left(1 + \frac{k^2}{\alpha^2}\right). \tag{S70}$$

In the long-wavelength regime $k/\alpha \ll 1$, these expressions simplify to $b \simeq c$ and $a/A_0 \simeq ck^2/(2\alpha)$. Eliminating $c$ yields the scaling relation of the main text,

$$\frac{a}{A_0} \simeq \frac{k^2}{2\alpha}\, b. \tag{S71}$$

Fig. 2(c) of the main text uses the relative drift of the two lanes. If the intrinsic drifts are symmetric, each lane drifts at $|\Delta b|/2$. Eliminating $\Delta T$ from the exact mode rates then gives

$$\frac{\langle a \rangle}{A_0} = \frac{k|\Delta b|}{4} \frac{\ln\left(1 + k^2/\alpha^2\right)}{\arctan(k/\alpha)}. \tag{S72}$$

In the long-wave limit this is $\langle a \rangle/A_0 \simeq k^2|\Delta b|/(4\alpha)$.

#### S7. EVOLUTION OF A TRIANGULAR TRAIL VIA FOURIER MODES

We now analyze the evolution of an initially triangular trail under the macroscopic equation

$$\partial_T y = -\,c\,\partial_x y + \frac{c}{2\alpha}\,\partial_{xx} y, \tag{S73}$$

and show explicitly how smoothing and phase drift emerge from the decay of higher Fourier modes.

A triangular wave of wavelength $\lambda_0 = 2\pi/k$ and amplitude $A_0$ can be expanded as a Fourier sine series containing only odd harmonics,

$$y(x,0) = \frac{8A_0}{\pi^2} \sum_{n=0}^{\infty} \frac{(-1)^n}{(2n+1)^2} \sin\left[(2n+1)kx\right]. \tag{S74}$$

Each term in the sum corresponds to a spatial Fourier mode with wavenumber $k_n = (2n+1)k$.

Because Eq. (S73) is linear and diagonal in Fourier space, each mode evolves independently. From the solution for a single mode, we obtain

$$\sin(k_n x) \;\longrightarrow\; e^{-\gamma(k_n)T} \sin\left(k_n x - \omega(k_n)T\right), \tag{S75}$$

with

$$\omega(k_n) = c\,k_n, \qquad \gamma(k_n) = \frac{c\,k_n^2}{2\alpha}. \tag{S76}$$

Substituting into Eq. (S74) yields the trail shape at time $T$,

$$y(x,T) = \frac{8A_0}{\pi^2} \sum_{n=0}^{\infty} \frac{(-1)^n}{(2n+1)^2} e^{-\gamma(k_n)T} \sin\left[(2n+1)kx - \omega(k_n)T\right]. \tag{S77}$$

The decay rate $\gamma(k_n) \propto k_n^2 \propto (2n+1)^2$ increases rapidly with harmonic number. As a result, higher-frequency components of the triangular wave are suppressed much more quickly than the fundamental mode. For example, the next dominant harmonic, corresponding to $n = 1$, decays 9 times as fast as the first harmonic, corresponding to $n = 0$. The trail is therefore quickly dominated only by the lowest wavenumber component $k_0 = k$, yielding

$$y(x,T) \;\approx\; \frac{8A_0}{\pi^2} e^{-\gamma(k)T} \sin\left(kx - \omega(k)T\right). \tag{S78}$$

Thus, the macroscopic dynamics predict that an initially triangular trail both drifts and smooths over time, with sharp features progressively erased and the shape approaching an effective sinusoid. This behavior is consistent with the numerical simulations and experimental observations reported in the main text. Figure S2 shows the corresponding microscopic rewriting sequence.

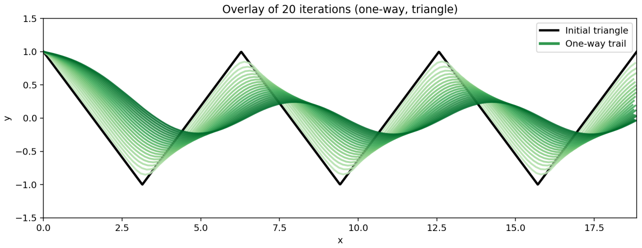


FIG. S2: Overlay of successive trails generated by the microscopic simulation for a triangular initial geometry. The initial prescribed trail is shown in black, while each successive colored curve represents the trail deposited after one rewriting iteration. Repeated rewriting produces a systematic horizontal shift of the pattern together with a gradual reduction of its amplitude. The sharp features of the triangle are progressively smoothed while the overall drift persists, in agreement with the Fourier-mode analysis of this section.

#### S8. INDIVIDUAL TRAFFIC DIRECTIONS DO NOT EXHIBIT THE DRIFT–DECAY SCALING

Figure S3 shows the analogue of the relative scaling plot of the main text when the two counter-propagating traffic directions are analysed separately. The normalized amplitude-decay slope $a_\pm/A_0$ is plotted against the corresponding shift rate $k^2 b_\pm$ for each flux.

Unlike the relative quantity presented in the main text, neither traffic direction exhibits a clear or systematic dependence between the decay and drift rates as predicted by the scaling relation of the main text.

The long-wave relation of the main text predicts that the relative decay $\langle a \rangle/A_0$ is linear in $k^2|\Delta b|$, and not in the relative drift $|\Delta b|$ alone, where $\Delta b = b_+ - b_-$. Figure S4 tests that distinction on the same $N = 20$ experiments. A straight-line fit of $\langle a \rangle/A_0$ against $|\Delta b|$ gives $R^2 = 0.57$. The same fit against $k^2|\Delta b|$ gives $R^2 = 0.78$. The relation with the drift alone is the weaker one.

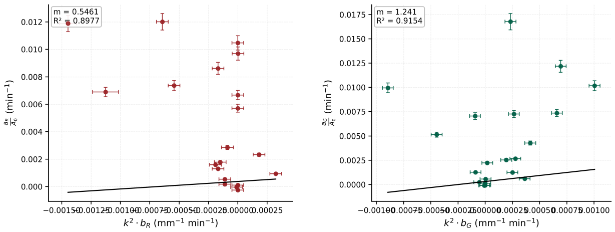


(a) $v_x > 0$

(b) $v_x < 0$

FIG. S3: Drift–decay scaling test performed separately for the two counter-propagating traffic directions. (a) Normalized decay slope $a_+/A_0$ plotted against $k^2 b_+$ for ants travelling in the positive-$x$ direction. (b) Corresponding plot of $a_-/A_0$ versus $k^2 b_-$ for ants travelling in the negative-$x$ direction. In contrast to the relative quantity analysed in the relative scaling plot of the main text, neither individual traffic direction exhibits a systematic trend, motivating the use of the relative shift rate $\Delta b = b_+ - b_-$ in the main text.

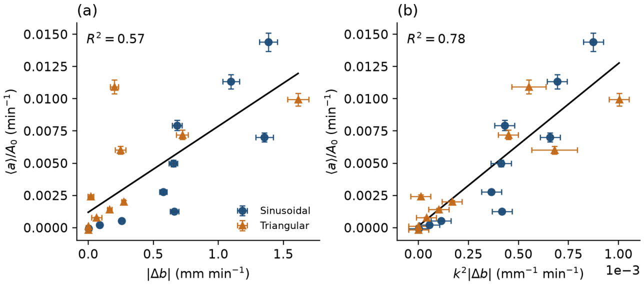


FIG. S4: Relative decay against the relative drift, with and without the factor $k^2$. (a) $\langle a \rangle/A_0$ plotted against $|\Delta b|$. (b) The same decay plotted against $k^2|\Delta b|$. Circles are sinusoidal experiments and triangles are triangular experiments. Error bars are the standard errors of the linear fits over each experiment's analysis window. The black lines are ordinary linear fits.

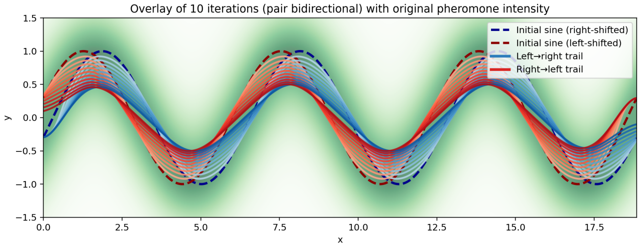


(a) Broad pheromone field

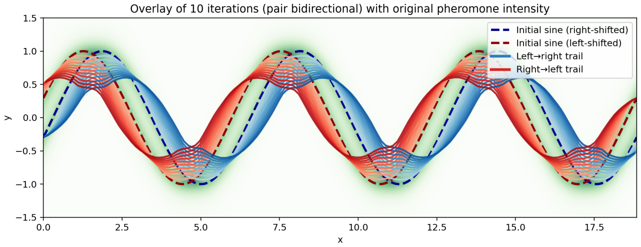


(b) Localized pheromone field

FIG. S5: Bidirectional trail-rewriting simulations. The dashed black curves indicate the initial trails, while the green background shows the corresponding pheromone intensity. (a) When the pheromone field is too broad, the two counter-propagating trails merge into a single diffuse pheromone landscape. (b) With a sufficiently localized pheromone field, the two trails remain distinguishable and evolve as separate rewritten trails.

#### S9. BIDIRECTIONAL SIMULATIONS WITH TWO TRAILS

The analytical theory of the main text describes the rewriting of a single trail. In the experiments, however, ants travel simultaneously in opposite directions, producing two nearby pheromone trails. To compare the model with experiment, we therefore implemented simulations in which two counter-propagating trails are rewritten simultaneously within the same pheromone field.

A crucial ingredient of these simulations is that the two trails must begin with a small spatial separation, as observed experimentally. Before the corridor is lifted, ants moving in the two directions tend to follow opposite walls of the corridor. When the corridor is removed, the two fluxes therefore do not start from exactly the same trail, but from two nearby trails with an initially very small separation. This initial offset is essential: when the two simulated fluxes are initialized on the same trail, the subsequent rewriting does not produce the experimentally observed relative phase drift. Although our simulations identify the initial separation between the two lanes as essential for the emergence of relative drift, this separation was not varied experimentally.

The two trails must also remain distinguishable in the pheromone field sensed by the ants. If the pheromone field is too broad, the signals produced by the two nearby trails merge into a single diffuse landscape, and the counter-propagating trajectories progressively converge. Figure S5 illustrates this effect. The green background shows the pheromone intensity generated by the initial trails, shown as dashed black curves. For a broad pheromone field, the two trails merge into a single pheromone haze. For a more localized pheromone field, the two trails remain distinguishable, allowing the two counter-propagating trails to evolve separately.

##### S9.1. Coupled and decoupled rewriting of the two lanes

Figure S5(b) lets each ant sense the pheromone of both trails. To ask whether the other lane changes the rewrit-

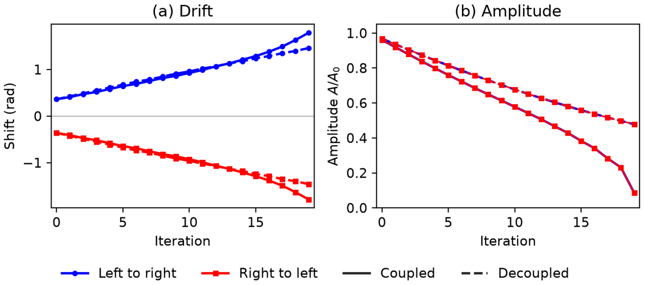


FIG. S6: Coupled and decoupled rewriting of the two lanes. (a) Longitudinal shift. (b) Amplitude. Blue, left to right; red, right to left. Solid curves, coupled run, in which each ant senses both trails. Dashed curves, decoupled run, in which each ant senses only its own trail. The two lanes have the same amplitude, so the blue and red curves in (b) coincide.

ing, we repeated that localized run with the same initial trails and the same parameters (Table S4), and let each ant sense only the trail deposited by its own direction of travel. Figure S6 shows the longitudinal shift and the amplitude of both lanes in the two runs.

In both runs the lane travelling to the right drifts to the right, the lane travelling to the left drifts to the left, and the two amplitudes remain equal. Over most of the run the shift and the amplitude of each lane change approximately linearly. Near the end of the coupled run the curves leave that linear trend: the amplitude falls sharply and the shift speeds up. The rates below are averages over the linear part of each run.

The shift rate is 0.061 radians per iteration when each ant senses both trails, and 0.058 radians per iteration when each ant senses only its own trail. The fractional amplitude decay, the mean drop of the amplitude as a fraction of its current value, is 0.057 per iteration in the coupled run and 0.036 per iteration in the decoupled run. The shared field leaves the drift speed nearly unchanged. In the linear regime the two lanes are therefore effectively decoupled: the presence of the other lane does not slow the drift, and each lane continues to move in the direction of its own traffic. The same shared field does make the amplitude fall faster.

#### S10. BIDIRECTIONAL TRAFFIC AND THE FORMATION OF TWO LANES IN THE CORRIDOR

A central experimental observation is that, even before the corridor is removed, the two counter-propagating fluxes do not share a single centerline. Instead, outbound and homebound ants occupy two nearby lanes along opposite walls of the Perspex channel. This section documents that lane structure experimentally and explains why such a configuration is expected for *bidirectional trail traffic* in a narrow, curved corridor. It also clarifies how corridor laning differs from the pheromone-steering model developed in the main text.

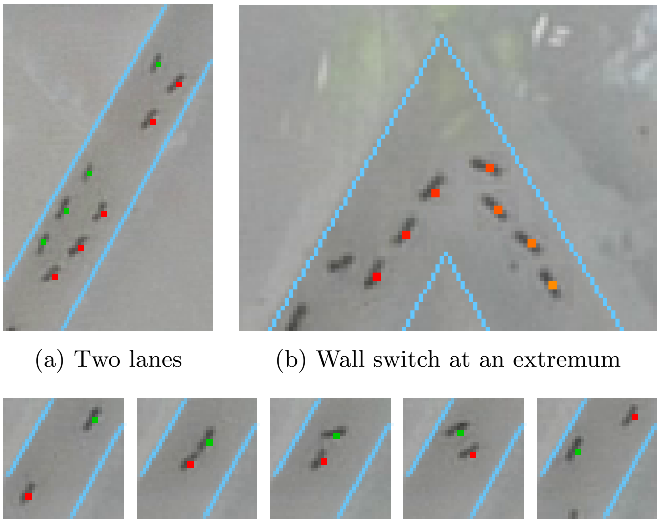

(a) Two lanes

(b) Wall switch at an extremum

(c) Lane-preserving encounter

FIG. S7: Experimental evidence for bidirectional laning inside the Perspex corridor (experiment `20170719b`). (a) Opposite traffic directions occupy opposite walls of the channel (red and green markers). (b) Near a crest or trough, an ant switches from one wall to the other; successive positions are shown as a red-to-orange sequence, and light-blue lines delineate the corridor boundaries. (c) Sequence of frames (left to right) in which two approaching ants pass while remaining in their respective lanes.

##### S10.1. Experimental evidence for corridor laning

Figure S7 summarizes three complementary observations from a representative sinusoidal-corridor experiment (`20170719b`). Panel (a) shows a zoomed region of the corridor during the imprinting phase: ants travelling in opposite directions occupy distinct walls, marked in red and green. Panel (b) shows how an individual ant switches from one wall to the other near a geometric extremum of the corridor: successive positions along its trajectory are marked by a red-to-orange sequence, while light-blue lines indicate the corridor boundaries. Panel (c) shows a short collision sequence assembled from successive frames: when two ants approach head-on, each continues in the direction consistent with its lane rather than exchanging walls, again marked in red and green.

Together these observations establish that (i) two lanes coexist along the corridor, (ii) wall changes occur preferentially near extrema, and (iii) encounters are resolved in a lane-preserving manner. The resulting small lateral separation between the two fluxes provides the initial condition assumed by the bidirectional rewriting analysis of the main text.

##### S10.2. Traffic on pheromone trails

Once a trail is established, large numbers of individuals travel simultaneously in opposite directions, and the colony benefits from maintaining a high flux while limiting disruptive interactions, especially head-on encounters [2–4]. A recurring solution in both experiments and models is *lane formation*: counter-propagating streams segregate laterally into distinct pathways rather than sharing a single line [5, 6]. Well-studied examples include army ants, in which outbound and returning foragers occupy separate lanes along densely populated raid trails [5], and leaf-cutting ants, in which mixed-direction traffic on cleared trunk trails is regulated by encounter rates and flow-dependent walking speeds [4]. Our corridor experiments differ in geometry from these classical trail systems, but the same principle applies: when two dense fluxes must move in opposite directions through a narrow channel, lateral segregation is a natural traffic organization.

##### S10.3. How ants are guided to opposite walls

It is useful to distinguish two types of points along a wavy corridor centerline: *Inflection points* and *Extrema*.

At inflection points, the channel is rather straight, and opposite fluxes can in principle remain separated. Thigmotactic wall-following comes into play, offering a robust alternative to navigating solely from a diffuse pheromone map. Moreover, as traffic builds up, ants moving in opposite directions minimize head-on collisions by remaining on separate lateral pathways. Such self-organized lane formation has been demonstrated directly in dense bidirectional ant trails [5, 6]. In the present setting, the corridor geometry selects a particularly simple lane structure: one flux along each wall.

At extrema, the situation is different: as both directions attempt to follow the *same* centerline, their paths meet head-on at every crest and trough. These crossings are further supported by the fact that ants exhibit *directional persistence*: an individual does not turn instantaneously when the guiding wall curves away. As the corridor bends, an ant that has been following one wall continues for a short distance along its previous heading before re-aligning with the boundary. At extrema, where the bend is sharpest, this persistence carries ants farther toward the opposite wall. Related work on ant traffic emphasizes that encounter rates, walking speed, and local interactions strongly shape how flows reorganize under crowding [2–4].

##### S10.4. Relation to the steering model of the main text

The microscopic model introduced in the main text describes how an ant *follows* an existing pheromone trail in the absence of lateral confinement. It combines Weber-law contrast sensing, short-term memory, and steering in response to changes in contrast. That model was designed to explain the *rewriting* of established trails during the free-motion phase, not the initial emergence of lanes inside the corridor.

In particular, the model does not include hard walls, explicit ant–ant collision avoidance, or head-on encounter rules. Accordingly, it should not be interpreted as a derivation of corridor lane formation from pheromone sensing alone. At a crest or trough, instantaneous bilateral contrast does not uniquely specify the correct continuation along a single trail, as identical contrast values can arise at different positions and headings. In the corridor, this ambiguity is resolved by confinement and traffic organization; after the corridor is removed, it is resolved by the existence of two distinct pheromone trails.

The lane structure established during the corridor phase is therefore an *initial condition* for the theory developed later in the paper. The small separation between the two trails is essential for the relative phase drift analysed in the main text and for the bidirectional simulations of Sec. S9. The steering model explains how each trail is subsequently rewritten; bidirectional traffic in the corridor explains why two trails are present to begin with.

#### S11. COMPARISON WITH ALTERNATIVE STEERING RULES

To assess whether the observed trail rewriting is a generic consequence of chemotactic steering or depends on the specific steering law proposed in the main text, we repeated the numerical rewriting procedure using several alternative microscopic models from the literature. In each case, the simulations were performed under the same conditions as those used throughout this work, differing only in the steering rule governing the ant's motion.

We first considered a simple chemotactic model in which the ant instantaneously steers toward the antenna receiving the stronger pheromone signal. This model produces progressive smoothing of the trail geometry but no systematic phase drift along the trail direction.

We next implemented a rule in which the turning rate is proportional to the instantaneous Weber variable [1],

$$\dot{\theta} \propto \delta,$$

rather than to its temporal derivative. Like the previous model, this rule produces attenuation of the trail amplitude but no measurable longitudinal phase shift.

Finally, we examined a gradient-maximization strategy inspired by Yovel [7]. In this model, an ant probes its immediate surroundings and selects the heading that maximizes the bilateral pheromone contrast,

$$|S_R - S_L|.$$

This approach was also inspired by [8], where ants showed that they probed their environment using their antennae.

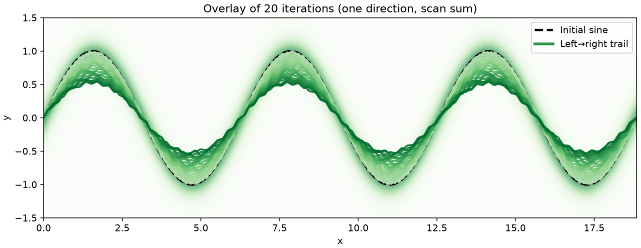


(a) Instantaneous stronger-antenna steering

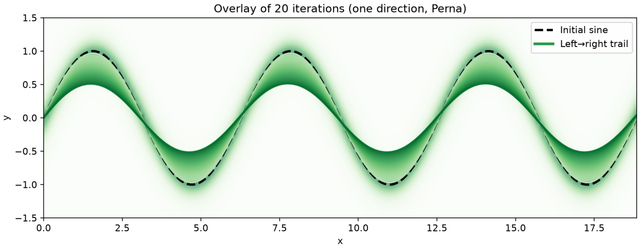


(b) Instantaneous Weber rule $\dot{\theta} \propto \delta$

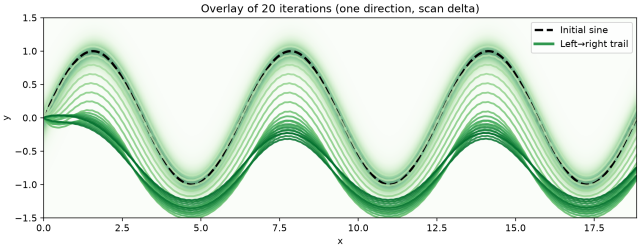


(c) Gradient-maximization model

FIG. S8: Trail rewriting obtained using alternative microscopic steering rules. (a) Instantaneous steering toward the antenna receiving the stronger pheromone signal. (b) Turning rate proportional to the instantaneous Weber contrast [1], $\dot{\theta} \propto \delta$. (c) Gradient-maximization model inspired by Yovel [7]. None of the alternative models reproduces the longitudinal phase drift observed experimentally.

Figure S8 compares the trail rewriting obtained with these three steering rules. Although the first two models produce a gradual reduction in trail amplitude, none of the alternative models generate a systematic phase drift along the trail. The emergence of both amplitude decay and longitudinal drift therefore appears to require a steering dynamics with a finite sensory memory, as incorporated in the present model through the dependence on $\dot{\delta}$.

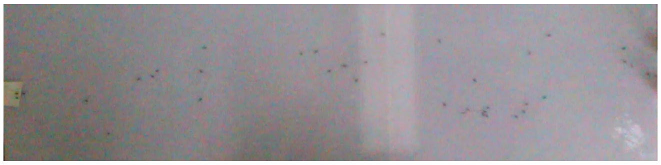

(a) Ant trajectories approximately one hour after corridor removal.

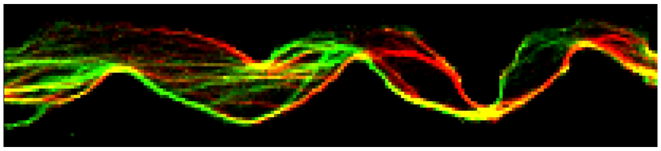

(b) Corresponding occupancy heat map.

FIG. S9: Long-time morphology of a sinusoidal trail. Ants take locally straighter shortcuts across the original wave, and the pattern is no longer well described by a single phase and amplitude.

#### S12. LONG-TIME PATH SHORTENING WITHOUT CONVERGENCE TO A STRAIGHT TRAIL

The main text analyses early and intermediate trail evolution, while the imprinted wavy geometry remains well defined. On longer timescales the dynamics enter a different regime: ants take local shortcuts across the waves, average path lengths decrease, and a single phase–amplitude description ceases to be adequate. Whereas Fig. 1(c) of the main text concerns the length of the *averaged* nest–food centerline, this section (Sec. S12) reports the complementary quantity: the average length of *individual* trajectories. This behaviour belongs to the classical problem of pheromone-mediated path shortening [9–12]. The open question is whether a strongly curved initial trail ultimately collapses onto a thin, nearly straight route, or whether the initial geometry continues to organise traffic for a long time.

Figure S9 shows a representative sinusoidal experiment about three hours after corridor removal. Many ants no longer follow the full imprinted waveform. Instead, they cut across successive peaks and troughs. The resulting traffic is more heterogeneous than in the linear regime of the main text.

To quantify the shortening, we measured complete nest–food trajectories from a recording of one sinusoidal experiment about three hours after corridor removal (a total of 14 ants sampled, both traffic directions pooled). Figure S10(a) shows the raw trajectories. Relative to the straight-line distance between the endpoints of the initial trail (the geometrically optimal route), the initial trail is about 33% longer than optimal. At long times, the mean raw path length decreases to about 21% above this optimum.

Because the initial trail was formed inside a corridor, it is essentially free of the positional jitter present in free

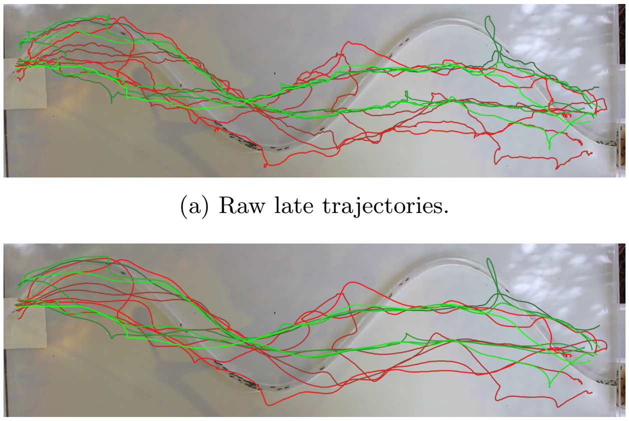

(a) Raw late trajectories.

(b) Same trajectories after extremely mild smoothing.

FIG. S10: Late trajectories overlaid on the arena three hours after corridor removal. Different shades of red and green distinguish individual ants in the two traffic directions. (a) Raw data. (b) Mild smoothing In both cases the mean path shortens relative to the initial trail and approaches the straight-line optimum, yet the flow remains a curved bundle rather than a single thin line.

trajectories. For a fairer geometric comparison we therefore also apply a mild smoothing to the late trajectories [Fig. S10(b)]. With this correction, the mean late path length is about 12% above the straight-line optimum. In both analyses, length decreases, yet the late paths remain a dispersed bundle betraying the vestiges of the original wavy geometry rather than collapsing onto a unique thin straight trail.

Thus path shortening occurs, as expected from pheromone feedback [9, 11], and brings average travel distance closer to optimal. What remains incomplete is convergence onto one thin straight route, which never transpired in our time window. This is not because ants are unable to travel straight when other navigational systems are available: desert ants of the genus *Cataglyphis*, for example, return home along nearly straight trajectories by path integration [13, 14]. Rather, once a strongly curved pheromone trail has been established, subsequent following and reinforcement can remain trapped for a long time in a family of shortened but still geometrically non-unique routes.

#### S13. EFFECT OF WIND ON DRIFT AND DECAY RATES

Air currents in the experimental arena can transport the deposited pheromone between successive rewriting events. Here we extend the macroscopic theory of the main text to include this effect and show that, within the same linear approximation, wind modifies only the measured *drift* slope $b$ while leaving the *amplitude-decay* slope $a$ unchanged.

##### S13.1. Wind-advected guiding trail

In the derivation of the main text, each coarse-grained rewriting step takes as input the trail deposited at the previous step. If, before ants traverse the trail again, the pheromone field has been displaced by wind, the ants follow an advected centerline rather than the raw profile from the previous step. Denoting by $(\Delta x_N, \Delta y_N)$ the wind-induced displacement between steps $N-1$ and $N$, the guiding trail is

$$y_{\text{trail}}(x) = y_{N-1}(x + \Delta x_N) + \Delta y_N, \tag{S79}$$

instead of $y_{N-1}(x)$. The longitudinal shift $\Delta x_N$ translates the wave pattern along the arena, whereas the transverse shift $\Delta y_N$ raises or lowers the entire trail without changing its shape.

##### S13.2. Modification of the rewriting operator

Repeating the small-slope reduction of the main text with Eq. (S79) as the guiding trail gives, for the slope field $u_N \equiv \partial_x y_N$,

$$\partial_x u_N(x) + \alpha\, u_N(x) = \alpha\, u_{N-1}(x + \Delta x_N), \tag{S80}$$

which differs from the windless map only by the shifted argument on the right-hand side. The transverse displacement $\Delta y_N$ does not appear in Eq. (S80), because it adds a constant to $y$ and therefore does not affect its derivative.

Expanding in spatial Fourier modes, $\hat{u}(k, N) = \int u_N(x) e^{-ikx}\, dx/(2\pi)$, the shift $x \mapsto x + \Delta x_N$ multiplies each mode by a pure phase factor $e^{ik\Delta x_N}$. The recurrence therefore becomes

$$\hat{u}(k, N) = \lambda(k)\, e^{ik\Delta x_N}\, \hat{u}(k, N-1), \qquad \lambda(k) = \frac{\alpha}{\alpha + ik}, \tag{S81}$$

where $\lambda(k)$ is the same mode multiplier derived in the main text. The rewriting dynamics encoded in $\lambda(k)$ are unchanged; wind enters solely through the additional phase $e^{ik\Delta x_N}$.

##### S13.3. Continuum limit with average wind speed

Introduce, as before, a continuous rewriting-time variable $T = N\Delta T$. If the wind varies from step to step, define the *average longitudinal wind speed* over the measurement window as

$$V_w \equiv \frac{1}{T} \sum_{j=1}^{N} \Delta x_j, \tag{S82}$$

i.e. the net longitudinal displacement of the trail divided by the elapsed time. Physically, $V_w$ is the speed at which air currents would carry a passive tracer along the arena in the longitudinal direction; it has the same units (length per time) as the measured drift slope $b$.

Unwinding Eq. (S81) over $N$ steps gives

$$\hat{u}(k,T) = \lambda(k)^N \, e^{ik \sum_j \Delta x_j} \, \hat{u}(k,0) = \lambda(k)^N \, e^{ikV_w T} \, \hat{u}(k,0). \tag{S83}$$

The factor $\lambda(k)^N$ is identical to the windless case and controls the amplitude of each spatial mode. The factor $e^{ikV_w T}$ is a rigid translation of the pattern toward decreasing $x$ at speed $V_w$ and does not change the mode magnitude.

Taking the continuum limit $\Delta T \to 0$ as in Sec. S5 S5.6, Eq. (S83) yields

$$\partial_T \hat{u}(k,T) = \big[\mu(k) + ikV_w\big]\hat{u}(k,T), \tag{S84}$$

where $\mu(k) = (\Delta T)^{-1} \ln \lambda(k)$ is the generator derived above. In real space, and in the long-wavelength approximation, Eq. (S84) corresponds to

$$\partial_T y = -(c - V_w)\,\partial_x y + \frac{c}{2\alpha}\,\partial_{xx} y, \tag{S85}$$

which differs from the continuum equation of the main text only by the replacement $c \to c - V_w$ in the advection term; the diffusion coefficient is unaffected.

##### S13.4. Effect on the measured slopes $b$ and $a$

For a sinusoidal initial trail $y(x,0) = A_0 \sin(kx)$, Eq. (S83) gives

$$y(x,T) = A_0 \, e^{-\gamma(k)T} \, \sin\!\big(kx - \omega(k)T + kV_w T\big), \tag{S86}$$

where $\omega(k)$ and $\gamma(k)$ are the drift and decay rates derived in the main text and are *independent of wind*. The pattern therefore translates at the combined speed $\omega(k)/k - V_w$, while its amplitude decays at the same rate $\gamma(k)$ as in the absence of wind.

Comparing with the experimental definitions $\Delta x(T) \approx b\,T$ and $A(T) \approx A_0 - a\,T$, we identify

$$\boxed{b = b_0 - V_w,} \tag{S87}$$

where $b_0 = \omega(k)/k$ is the intrinsic drift slope predicted by the steering model, and

$$\boxed{a \ \text{ unchanged by wind.}} \tag{S88}$$

Equation (S88) follows directly from the fact that wind contributes only a phase factor in Eq. (S81) and therefore does not alter the magnitude $|\lambda(k)|$ that governs amplitude decay. Intuitively, wind *moves* the existing pheromone pattern but does not, within this linear description, make the wave smoother or rougher.

The drift–decay scaling relation of the main text, $a/A_0 \simeq (k^2/2\alpha)\,b$, was derived under the assumption $V_w = 0$. When wind is present, substituting $b_0 = b + V_w$ shows that a nonzero average wind speed introduces a constant offset in a plot of $a/A_0$ versus $k^2 b$, without changing the decay rate itself. By contrast, the *relative* drift $\Delta b = b_+ - b_-$ is unaffected if both counter-propagating trails experience the same wind advection, because $V_w$ cancels in the difference. This provides a simple explanation for why individual drift slopes may vary between experiments while the relative drift–decay relation continues to hold.

#### S14. JUSTIFICATION OF THE LINEAR REGIME

In the main text, the quantitative analysis of each experiment is restricted to a finite time interval—the *linear regime*—during which the two lane amplitudes and the two longitudinal shifts evolve approximately linearly. The gray bands in Fig. S2 mark these intervals. Here we document how the intervals were chosen and provide statistical support for (i) treating the evolution inside each interval as linear and (ii) using a single shared end time for all four observables.

##### S14.1. Window selection and linearity inside the window

For each experiment, the analysis window $[t_0, t_1]$ was identified by inspecting the four time series (amplitude and shift for each traffic direction) and selecting a contiguous interval over which all four quantities appear approximately linear. The same $[t_0, t_1]$ was then used for all four linear fits, so that the reported amplitude-decay and phase-drift rates refer to a common period of the experiment. Let $D = t_1 - t_0$ denote the duration of this window.

As a quantitative check, we recompute the coefficient of determination $R^2$ of a straight-line fit to each usable series on the published interval $[t_0, t_1]$. Across experiments this yields a median $R^2$ of 0.95 (Fig. S11), with approximately two thirds of all curve fits satisfying $R^2 \geq 0.9$. Thus, once the window has been chosen, the linear description is an accurate summary of the data inside it. We emphasize that $R^2$ is used here as a *descriptive* measure of goodness of fit within a preselected window, not as an automatic rule for locating $t_0$ or $t_1$: maximizing $R^2$ over candidate end times is a biased selector of intervals and is not, by itself, a standard criterion for defining a dynamical regime.

##### S14.2. Do the four quantities leave the linear regime together?

The main text notes that the approximately linear evolution of the four observables tends to break down at nearly the same time. To test this statement we estimate, independently for each curve, a residual-based

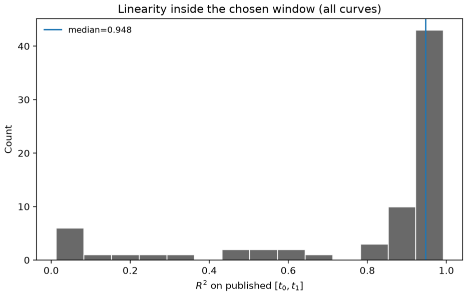


FIG. S11: Distribution of linear-fit $R^2$ values for all directional amplitude and shift series, evaluated on the published analysis windows $[t_0, t_1]$. The vertical line marks the median ($R^2 \simeq 0.95$).

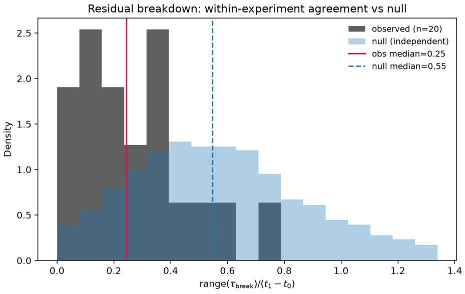


FIG. S12: Within-experiment spread of residual-based breakdown times, $\mathrm{range}(\tau)/D$, compared with an independence null in which breakdown times are drawn randomly on the same search grid. Observed median $\simeq 0.25$; null median $\simeq 0.55$. In 18/20 experiments the four (or fewer usable) curves agree to within half a window duration.

breakdown time $\tau$.

*a. Operational definition.* On the first half of the published window, $[t_0, t_0 + D/2]$, we fit a reference straight line and record the residual standard deviation $\sigma$ on that calibration segment. Keeping the reference line fixed, we then examine later times and compute a short rolling average of the absolute residual (window of five samples). We define $\tau$ as the first time at which this rolling residual exceeds $3\sigma$ for three consecutive samples. Curves that remain consistent with the early linear trend throughout the scanned interval, or that cannot be calibrated (e.g. essentially constant signals), do not contribute a breakdown time.

*b. Within-experiment agreement.* For each experiment with at least two detected breakdown times, we measure the normalized spread

$$\frac{\mathrm{range}(\tau)}{D} = \frac{\max_k \tau_k - \min_k \tau_k}{t_1 - t_0}, \tag{S89}$$

where the index $k$ runs over the curves that yielded a finite $\tau_k$. A value near zero means that the available observables leave the early linear trend almost simultaneously.

*c. Null comparison.* To ask whether the observed agreement exceeds what would be expected by chance, we construct an independence null for each experiment: drawing as many times as there are detected breakdowns, independently and uniformly from the same post-calibration time grid used in the search, we recompute $\mathrm{range}(\tau)/D$, and repeat this Monte Carlo sampling many times. The resulting null distribution is pooled across experiments.

*d. Result.* The observed median of $\mathrm{range}(\tau)/D$ is approximately 0.25, whereas the null median is approximately 0.55 (Fig. S12). In 90% of experiments the observed spread lies below the null median, and in 18/20 experiments $\mathrm{range}(\tau)/D \leq 0.5$. Thus the breakdown times cluster more tightly than expected under independent endings: the four quantities tend to leave the early linear trend in the same broad epoch, which supports using a single shared end of the linear regime. The agreement is not infinitely sharp—a typical residual spread of order $D/4$ remains—so the common end should be read as an empirical, experiment-wise criterion rather than as an exact simultaneous singularity. Nearly constant series (vanishing slope), for which a residual scale cannot be defined, are omitted from the breakdown comparison for that experiment; the remaining observables are still required to agree.

##### S14.3. Relation to the published end time $t_1$

The residual analysis supports a *shared* ending epoch; it does not by itself uniquely fix the numerical value of $t_1$. In particular, residual-based $\tau$ values often fall somewhat earlier than the published $t_1$ (typically by a fraction of $D$), consistent with a conservative window that continues a short distance into a still roughly linear stretch. Conversely, simply maximizing $R^2$ over candidate end times does not provide a stable or conventional definition of $t_1$, because $R^2$ can remain high even after systematic curvature has begun.

Accordingly, our working justification of the linear regime is twofold: (i) inside the published $[t_0, t_1]$, linear fits achieve high $R^2$ for the directional amplitude and shift series; (ii) residual-based breakdown times of those series agree across observables more strongly than under an independence null, so a single gray band is an appropriate empirical summary of when the linear description ceases to hold. The windows used for the slopes in the main text are those shown in Fig. S2.

#### S15. IMAGING AND TRAJECTORY PROCESSING

Individual trajectories were extracted from the overhead recordings using standard tracking methods, yielding the instantaneous positions and velocities of ants over time. To distinguish ants traveling from nest to food from those traveling in the opposite direction, trajectories were classified according to the sign of the longitudinal ($x$) component of their velocity. This separation allowed bidirectional traffic to be analyzed without mixing opposite flows.

To obtain a coarse-grained representation of the trail, we constructed spatial heat maps of ant occupancy. For each experiment, trajectories were accumulated over sliding time windows of five minutes, producing density maps that reflect the regions most frequently visited by ants during that interval. Separate occupancy maps were computed for the two traffic directions and overlaid in a single panel, with right-moving ants shown in red and left-moving ants in green. Examples of the resulting occupancy heat maps are shown in Fig. 1(d) of the main text, corresponding to the initial and later stages of the trail evolution illustrated in Fig. 1(a,b).

#### S16. EXTRACTION OF TRAIL GEOMETRY

For each heat map we extracted a one-dimensional trail centerline. For each longitudinal position $x$, the transverse coordinate $y$ of the trail was defined as the location of maximal occupancy, corresponding to the ridge of the density distribution. This procedure yields a centerline $y(x,t)$ characterizing the instantaneous geometry of the trail during a given time window.

To quantify the longitudinal displacement of the trail pattern, we computed the spatial autocorrelation of the extracted centerline,

$$C(\Delta x, t) = \int y(x,0)\, y(x+\Delta x, t)\, dx, \tag{S90}$$

where the integral is taken over the visible portion of the trail (so that both $x$ and $x + \Delta x$ are defined). We then find the lag $\Delta x$ that maximizes $C(\Delta x, t)$; this lag measures the longitudinal shift of the wavy pattern. Temporal changes in this maximizing lag define the *phase shift* of the trail. The resulting phase shift as a function of time is shown for a representative experiment in Fig. 1(f) of the main text.

The amplitude of the trail was obtained from the same centerline by identifying local maxima and minima of $y(x,t)$. The peak-to-trough distance was averaged over the visible region to obtain an effective amplitude $A(t)$. The corresponding temporal evolution of the trail amplitude is shown in Fig. 1(e) of the main text.

#### S17. EXPERIMENTAL SHIFT AND AMPLITUDE TIME SERIES

Table S1 lists the fitted amplitude-decay and drift rates for every experiment. These are the slopes used in the main text.

| **Shift (mm)** | **Amplitude (mm)** |
| --- | --- |

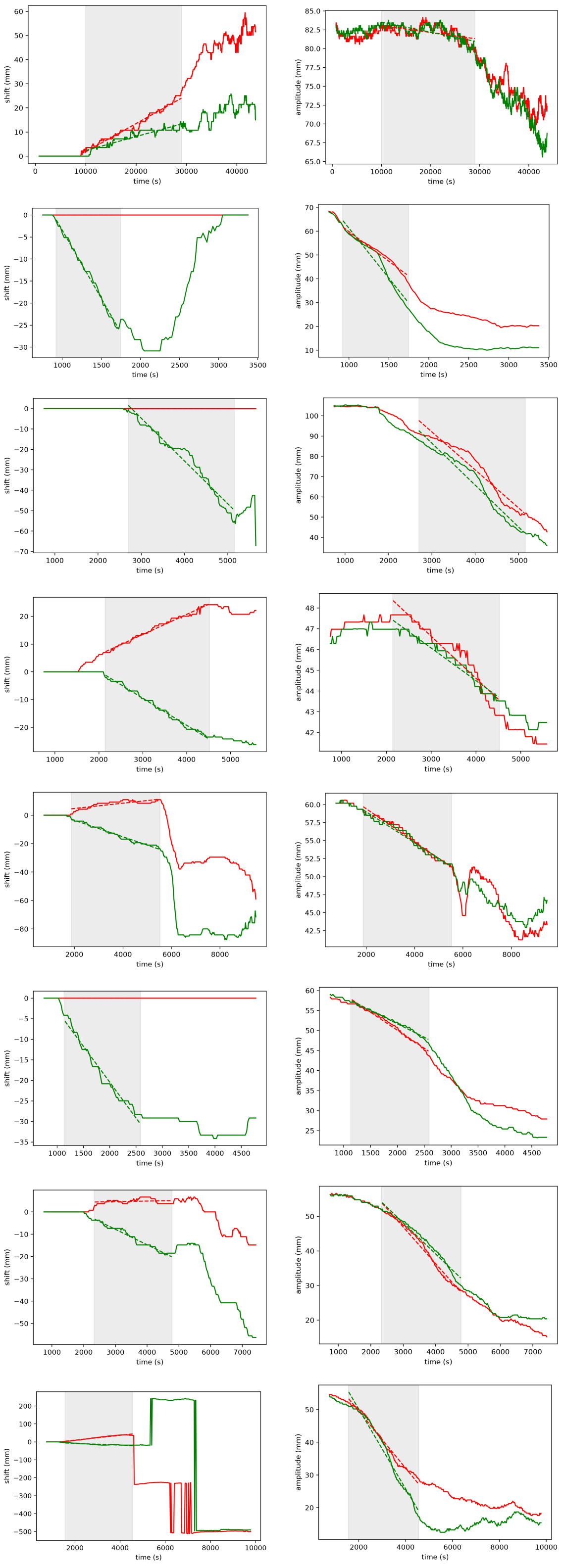

| Shape | $\lambda_0$ (mm) | $A_0$ (mm) | Right-moving flux ($v_x > 0$) | | Left-moving flux ($v_x < 0$) | |
|---|---|---|---|---|---|---|
| | | | $b$ (mm/min) | $a$ (mm/min) | $b$ (mm/min) | $a$ (mm/min) |
| sine | 250 | 54.6 | -1.02 | 0.656 | 0.367 | 0.916 |
| sine | 250 | 56.1 | -0.267 | 0.484 | 0.416 | 0.407 |
| sine | 250 | 59.1 | 0.000 | 0.338 | 0.654 | 0.253 |
| sine | 250 | 60.5 | -0.140 | 0.172 | 0.438 | 0.162 |
| sine | 250 | 68.1 | 0.000 | 0.713 | 1.10 | 0.829 |
| sine | 250 | 81.4 | -0.174 | 0.0136 | -0.0859 | 0.0199 |
| sine | 250 | 94.2 | -0.267 | 0.122 | 0.395 | 0.117 |
| sine | 285 | 182 | 0.000 | 1.21 | 1.35 | 1.34 |
| sine | 300 | 91.8 | -0.252 | 0.0487 | 0.00585 | 0.0512 |
| sine | 300 | 117 | -0.0250 | -0.00534 | -0.0215 | -0.0121 |
| triangle | 120 | 91.7 | -0.528 | 1.09 | -0.326 | 0.913 |
| triangle | 120 | 96.4 | -0.411 | 0.665 | -0.163 | 0.496 |
| triangle | 142 | 42.3 | 0.000 | -0.0110 | 0.000 | -0.00304 |
| triangle | 142 | 42.4 | 0.000 | 0.00469 | 0.000 | 0.00575 |
| triangle | 252 | 75.1 | -0.307 | 0.119 | -0.144 | 0.0948 |
| triangle | 252 | 86.2 | 0.292 | 0.200 | 0.311 | 0.219 |
| triangle | 252 | 90.1 | -0.241 | 0.160 | 0.0301 | 0.201 |
| triangle | 252 | 91.4 | -0.873 | 0.673 | -0.150 | 0.644 |
| triangle | 252 | 92.4 | 0.00243 | 0.896 | 1.62 | 0.940 |
| triangle | 252 | 139 | 0.519 | 0.130 | 0.583 | 0.0842 |

TABLE S1: Summary of trail-evolution measurements. Here $\lambda_0$ denotes the initial wavelength of the imprinted trail and $A_0$ its initial amplitude. The trail centerline is denoted by $f(x, t)$, where $x$ is the longitudinal coordinate and $t$ is time. Trajectories were separated by the sign of the longitudinal velocity component $v_x$: right-moving flux ($v_x > 0$) and left-moving flux ($v_x < 0$). Within the overlap (linear) regime, the amplitude was fit as $A(t) \approx A_0 - at$, and the shift slope $b$ is defined by the approximate translation relation $f(x + bt, t) \approx f(x, 0)$.

**Shift (mm)** **Amplitude (mm)**

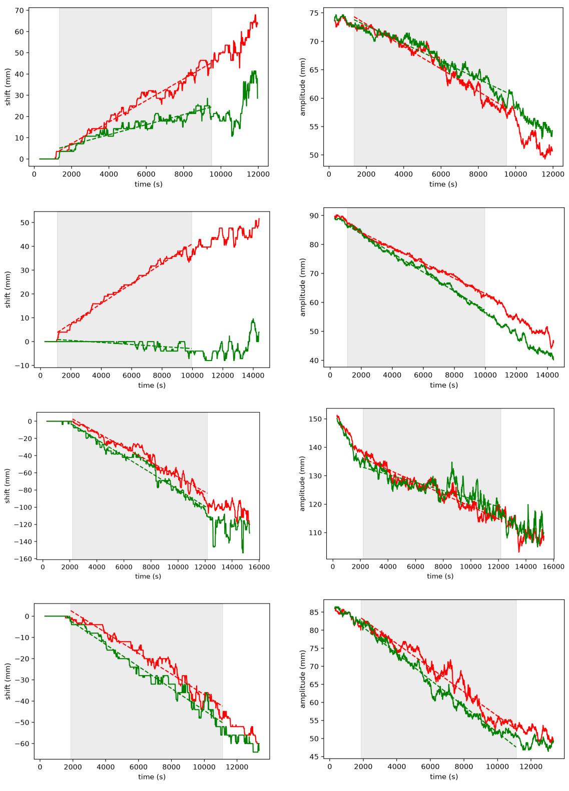



**Shift (mm)** **Amplitude (mm)**

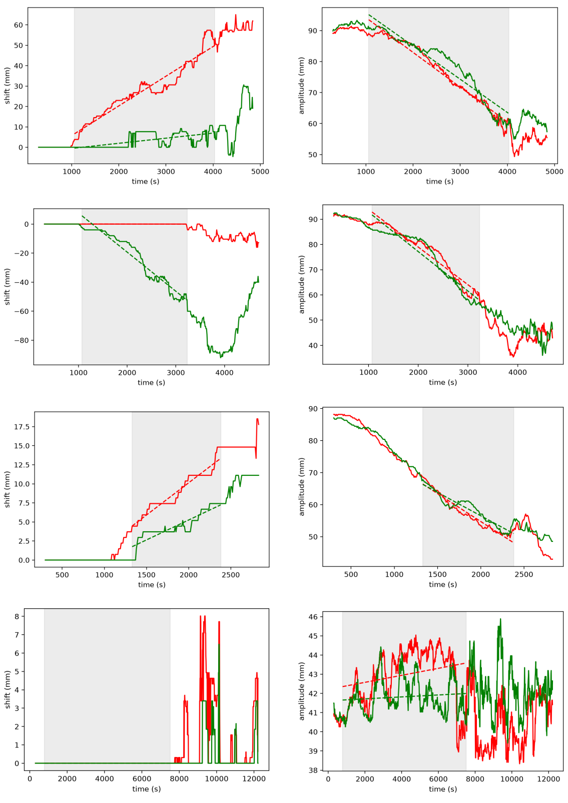

| **Shift (mm)** | **Amplitude (mm)** |
| --- | --- |

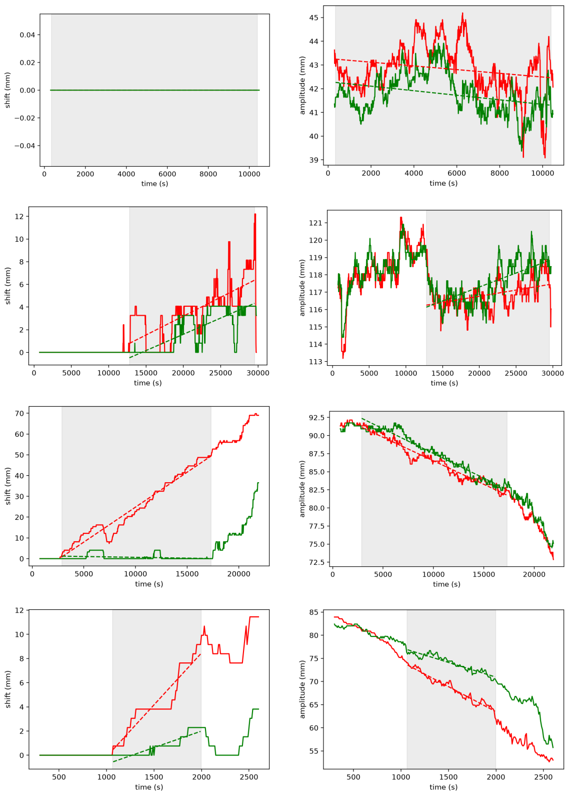


TABLE S2: Shift (left) and amplitude (right) time series for all experiments. Red and green curves correspond to the two directional populations; dashed lines are linear fits over the selected analysis window (gray band). Shift values use the corrected sign convention; vertical axes are in mm. For experiment 20170719b, only the camera-corrected version is shown.

#### S18. EXPERIMENTAL CENTRE-OF-MASS TIME SERIES

**Centre of mass (mm)**

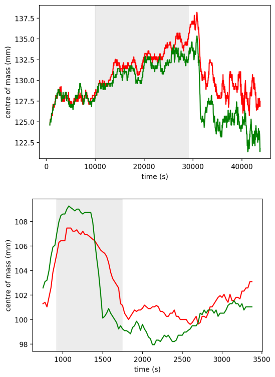


**Centre of mass (mm)**

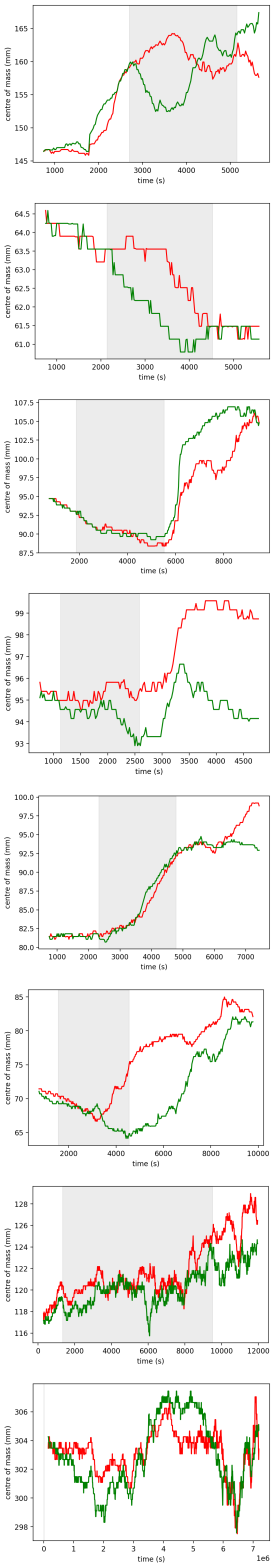

| Centre of mass (mm) |
| --- |
| 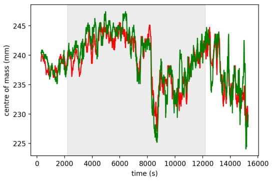 |
| 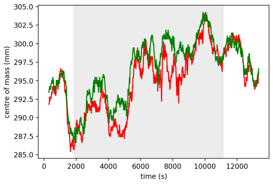 |
| 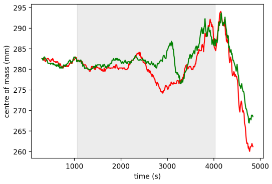 |
| 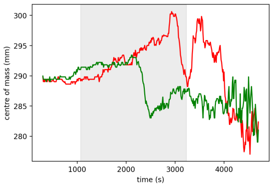 |
| 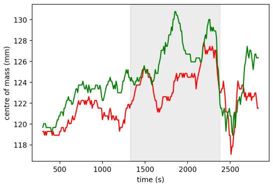 |
| 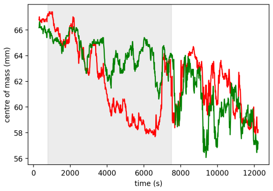 |
| 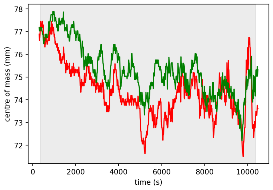 |
| 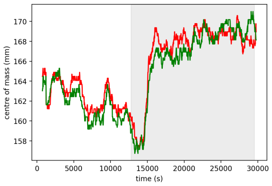 |

| Centre of mass (mm) |
| --- |
| 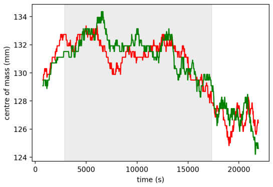 |
| 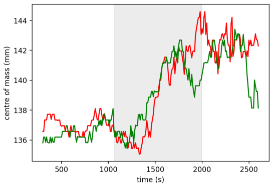 |

TABLE S3: Centre-of-mass time series for all experiments. Red and green curves correspond to the two directional populations; dashed lines are linear fits over the selected analysis window (gray band). At each time point, the centre of mass is defined as the mean of the 5th and 95th percentiles of the ridge profile along the longitudinal coordinate; vertical axes are in mm. For experiment 20170719b, only the camera-corrected version is shown.

#### S19. SIMULATION PARAMETERS

The rewriting simulations share one protocol: a single virtual ant follows the current trail, deposits pheromone uniformly, and that deposit replaces the guiding trail. Lengths are in simulation units, with the initial wavenumber equal to one unless noted. Table S4 lists the runs that appear in the paper and in this Supplement.

The single-ant comparison is not run in the units of Table S4. One pixel is 0.801 mm and the frame rate is $50\,\mathrm{s}^{-1}$. The pheromone kernel is exponential, with sensing length $\ell = 8$ px (6.4 mm), antenna separation 4 px (3.2 mm), and lookahead 3 px (2.4 mm). The gain is $g = 12$ per frame, the memory time is $\tau = 3$ frames (0.060 s), and the timestep is $dt = 1$ frame (0.020 s), the interval over which the velocity is held constant. The maximum turn is $70^\circ$ per step. On the magenta paths the heading increment uses the contrast and the memory at the current frame,

$$\Delta\theta = g\big(\delta - \delta_m\big)\,dt + \sigma\xi, \tag{S91}$$

and the memory is then advanced by Eq. (S3), $\delta_m \leftarrow (1 - \eta)\delta_m + \eta\delta$ with $\eta = dt/\tau$. Here $\xi$ is an independent standard normal number. The kick has amplitude $\sigma = 0.30$ radians per frame and is not scaled by $\sqrt{dt}$. The whole increment, noise included, is then clipped to $\pm 70^\circ$. This amplitude was chosen so that the paths spread across the recorded trail. Each ant walks at the speed measured from its own track, multiplied by 1.08, and the pheromone field is taken from the ants that crossed the window during the preceding minute.

| Run | $v$ | $dt$ | $g$ | $\tau$ | $\ell$ | antenna sep. | lookahead | iterations |
|---|---|---|---|---|---|---|---|---|
| Sine rewriting (main text, Fig. 4) | 1 | 0.02 | 35 | 0.6 | 0.35 | 0.18 | 0.25 | 9 |
| Triangle rewriting (Fig. S2) | 1 | 0.15 | 15.4 | 0.65 | 0.35 | 0.18 | 0.25 | 20 |
| Bidirectional, localized field | 1 | 0.15 | 3.85 | 0.65 | 0.1 | 0.18 | 0.25 | 20 |
| Instantaneous Weber rule | 0.01 | 0.15 | 5 | — | 0.1 | 0.18 | 0.25 | 20 |
| Stronger-antenna rule | 0.01 | 0.15 | — | — | 0.1 | 0.18 | 0.25 | 20 |
| Gradient maximization | 0.01 | 0.15 | — | — | 0.1 | 0.18 | 0.25 | 20 |

TABLE S4: Parameters of the trail-rewriting simulations. The pheromone kernel is exponential in every run, and the maximum turn per step is $120^\circ$. The sine rewriting uses initial amplitude 1.25; the other runs use initial amplitude 1. The bidirectional run starts from two sines separated by a phase 0.3. The stronger-antenna and gradient-maximization rules do not use $g$ or $\tau$; each step they scan a $90^\circ$ window in $1^\circ$ steps. The single-ant comparison (main text, Fig. 2) uses the video's pixels and frames; its parameters are given below.

An individual ant and a flux of ants are different objects, so these values are not expected to equal the parameters of the collective rewriting. This choice also lies outside the regime $\delta - \delta_m \approx \tau\dot{\delta}$, in which $\alpha = g\tau C$. In that regime the trajectories depend on $g$, $\tau$, and $C$ only through the product $\alpha$, so the memory time is not fixed by the motion: any triple with the same product gives the same steering. Outside that regime, many different combinations still produce the same qualitative following. The product $g\tau C$ obtained from these single-ant parameters is therefore not comparable to the $\alpha$ extracted from the experimental drift and decay.

##### S19.1. Conversion of simulation units to experimental length and time scales

The sine rewriting in Fig. 4 of the main text counts iterations and has no clock. Its lengths are measured in units of the initial amplitude, the initial amplitude is 1.25, and the initial wavenumber is $k = 1$, so $A/\lambda = 1.25/(2\pi) \approx 0.20$. A linear fit to the amplitude and phase shift in that figure gives a phase shift $b_{\mathrm{sim}} \approx 0.056$ radians per iteration and a fractional amplitude decay $a/A_0 \approx 0.037$ per iteration. Since $k = 1$, the phase shift in radians is also the shift in simulation lengths. The exact relation of the main text, applied to this single trail, is

$$\frac{a}{A_0} = \frac{kb}{2} \frac{\ln\left(1 + k^2/\alpha^2\right)}{\arctan(k/\alpha)}. \tag{S92}$$

Inverting it gives

$$\frac{1}{\alpha_{\mathrm{sim}}} \approx 1.77 \tag{S93}$$

simulation lengths. Matching the simulation wavelength $2\pi$ to the mean experimental wavelength $240\,\mathrm{mm}$ converts one simulation length into $38\,\mathrm{mm}$, and therefore

$$\frac{1}{\alpha} \approx 68\,\mathrm{mm}. \tag{S94}$$

This agrees with the experimental value $68\,\mathrm{mm}$.

The time of one iteration comes from the same phase shift. By the end of Regime I the two lanes have separated by $0.13\lambda$ on average, so each lane has shifted by 0.41 radians. At 0.056 radians per iteration, that shift takes about 7 iterations. If the regime lasts about 60 minutes, one iteration lasts

$$\Delta T \approx 8\,\mathrm{min}. \tag{S95}$$

This is comparable to the evaporation time of the trail pheromone, about ten minutes.

The absolute rates in Eq. (S50) also contain $\Delta T$. With the simulation drift converted by the scales above to about $0.27\,\mathrm{mm/min}$, and with $\lambda = 240\,\mathrm{mm}$ and $1/\alpha = 68\,\mathrm{mm}$, those rates give a rewriting time of about 2.5 hours. They are derived for a gently sloping trail of negligible width, whereas the imposed waves have large slopes and the plume has a finite width. The ratio of the rates, Eq. (9) of the main text, is independent of $\Delta T$ and describes the experiments.

#### S20. HEADING NOISE IN THE LINEAR AND STOCHASTIC REGIMES

The rewriting iteration of the main text deposits the path of one ant and lets the next ant follow that path. The ant in that iteration does not fluctuate. Real ants do. This section adds the same heading noise in two regimes. In the linear regime the guiding sine is the one used in the main text, and the question is how a trail is passed from one ant to the next. In the stochastic regime the sine is shorter, and the question is whether that noise lets an ant cut across a bend.

The memory update is the discrete leaky integrator of Sec. S2,

$$\delta_m^{n+1} = (1 - \eta)\,\delta_m^n + \eta\,\delta^n, \qquad \eta = \frac{dt}{\tau}. \tag{S96}$$

The turn on that step uses the contrast and the memory sampled at step $n$. Heading noise is an extra kick on the same step,

$$\theta^{n+1} = \theta^n + g\left(\delta^n - \delta_m^n\right) dt + \sigma\,\xi^n. \tag{S97}$$

The variables $\xi^n$ are independent standard normal numbers, and $\sigma$ is a fixed angle per step. The deterministic piece is $g(\delta^n - \delta_m^n)\,dt$, so the noise sits on top of the usual steering and is not scaled by $\sqrt{dt}$. The whole increment, noise included, is then clipped at the same maximum turn as the other rewriting runs, $120^\circ$.

Both regimes use $v = 1$, $g = 66.7$, $\tau = 0.6$, $\ell = 0.35$, antenna separation 0.18, lookahead 0.25, and $dt = 0.1$, on an initial sine of amplitude 1. The noise amplitude is $\sigma = 0.30$ radians per step, about $17^\circ$. The linear regime keeps the period $2\pi$. The stochastic regime uses period $\pi$.

#### S20.1. Linear regime

##### *S20.1.1. One trail is destroyed*

In the first protocol the guiding trail is a single curve, as in the main-text iteration. The ant walks, and its path becomes the only trail offered to the next ant. Seven ants are sent in sequence. An ant that reverses is allowed to keep walking for about twenty length units, so the loss of the trail remains visible; the path is stopped at once if it leaves the window of the figure.

Figure S13(a) shows the result. The first ant still follows the sine. Each later ant is guided by the noisy path of the previous one, so the error is inherited in full. Within a few replacements the walk leaves the wave, folds back on itself, and no longer advances along the trail. Noise on a single deposited path ruins the rewriting.

##### *S20.1.2. A window of trails keeps the centerline*

In the second protocol the ant is guided by the previous twenty trails. The initial window is twenty copies of the same sine. Each new noisy path enters the window and the oldest trail leaves it. Because the Weber contrast is a ratio, twenty identical copies produce the same $\delta$ as one copy: a common factor cancels between the two antennae. The window mean is recorded after every full replacement of the twenty trails, seven times.

Figure S13(b) shows those means. They remain close to a sine. The amplitude falls and the pattern drifts to the right, as in the noiseless rewriting, while the individual noisy walks have been averaged out. The same $\sigma$ that breaks the one-trail protocol leaves a coherent centerline once the guide is a window of trails.

##### *S20.1.3. Why the average removes the noise*

The two outcomes follow from the way the pheromone of several trails is added. Consider $N$ trails that are graphs over the longitudinal coordinate, each a common centerline $c(x)$ plus a transverse deviation $\eta_k(x)$,

$$y_k(x) = c(x) + \eta_k(x). \tag{S98}$$

Near a gently sloping trail the pheromone of one trail depends on the transverse distance to it. Write $\rho(u)$ for that transverse profile. The exponential kernel of Eq. (S115) makes $\rho$ even, $\rho(-u) = \rho(u)$, with its maximum at $u = 0$ and its width set by $\ell$. The field of trail $k$ at height $y$ is then $\rho\big(y - c(x) - \eta_k(x)\big)$, and the guiding field is the sum

$$S(x, y) = \sum_{k=1}^{N} \rho\big(y - c(x) - \eta_k(x)\big). \tag{S99}$$

Assume the deviations are independent and symmetric about zero, as inherited from the symmetric heading noise while a trail stays near the centerline. Symmetry and the evenness of $\rho$ imply that the expected profile of one trail,

$$\bar{\rho}(u) = \mathbb{E}\big[\rho(u - \eta)\big], \tag{S100}$$

is itself even in $u$. Its maximum remains at $u = 0$. Therefore the expected field

$$\mathbb{E}[S] = N\,\bar{\rho}\big(y - c(x)\big) \tag{S101}$$

is symmetric about $y = c(x)$, and the centerline of the expected pheromone is the average of the trails. Symmetric noise broadens $\bar{\rho}$ relative to $\rho$. It does not move the peak.

The Weber contrast is the ratio of the two antennal readings. With $S_{L,R} = N\bar{s}_{L,R} + \sqrt{N}\,\zeta_{L,R}$, where $\bar{s}_{L,R}$

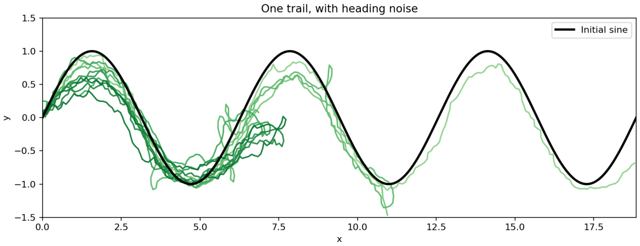


(a) One trail. Each curve is the path that replaces the guiding trail. Later walks are darker green.

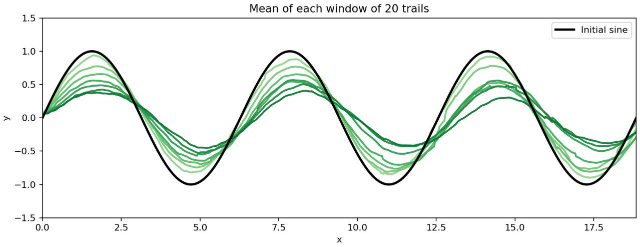


(b) Window of twenty trails. Each green curve is the mean of one window, after a full replacement of the twenty trails.

FIG. S13: Heading noise in the two rewriting protocols. The black curve is the initial sine. (a) When the walked path is the next trail, later ants leave the wave and turn back. (b) When each ant is guided by the previous twenty trails, the mean of the window keeps a drifting, decaying sine.

are the expected profiles at the two antennae and the $\zeta$ are random variables of order one,

$$\delta = \frac{S_R - S_L}{S_R + S_L} = \bar{\delta} + O\left(N^{-1/2}\right). \tag{S102}$$

Here

$$\bar{\delta} = \frac{\bar{s}_R - \bar{s}_L}{\bar{s}_R + \bar{s}_L} \tag{S103}$$

is the contrast of the expected field, which is the contrast of the averaged centerline. The factor $N$ cancels in the ratio, which is why identical copies of one trail steer exactly as one trail does. What remains of the disagreement among the trails is smaller than the fluctuation of a single trail by $\sqrt{N}$.

The heading noise of the walking ant is still there. Equation (S97) adds $\sigma\xi^n$ to that ant alone. The window removes it from the guide seen by the next ant. Replacing the oldest trail by the new path changes the window mean by

$$\Delta\bar{y} = \frac{y_{\text{new}} - y_{\text{oldest}}}{N}, \tag{S104}$$

so a deviation of order one in one path shifts the centerline by order $1/N$. For the one-trail protocol, $N = 1$ and Eq. (S104) passes the whole noisy path to the next ant. Once that path folds and turns back it is no longer a graph of the form (S98), the symmetry about $c(x)$ no longer describes it, and the wave is lost. For $N = 20$ the same kick is diluted, and the recorded centerline stays the sine of Fig. S13(b).

Figure S14 opens one curve of Fig. S13(b): the twenty walks in the middle window, laid on top of each other. The walks scatter, and a few leave the wave or stop early. The magenta curve is their average at each $x$. It is one sine, already lower and shifted relative to the initial trail. This is the relation in Fig. 2 of the main text. There the black experimental paths and the magenta noisy simulations spread about a common arc, and the green noiseless simulations lie on its centerline. The heat maps in Fig. 1(d) of the main text are the same kind of average, read as the transverse position of maximal occupancy (Sec. S16). In both cases, and in Eq. (S101), the object that carries the geometry is the average.

In one experiment, taken as an example, 1,032 distinct ants crossed a single station during a ten-minute interval, comparable to the characteristic lifetime of the trail pheromone [15]. Thus, the experimentally observed trail geometry reflects the collective contribution of a large number of individual passages, supporting the coarse-grained averaging procedure employed here.

The interchange has a limit. The step that advances the ant, $x \leftarrow x + v\,dt\cos\theta$ and $y \leftarrow y + v\,dt\sin\theta$, is nonlinear, so the expected path of one noisy ant is not exactly the noiseless path on the same trail. Equation (S102) says that the contrast computed from the window converges to the contrast of the mean centerline. It does not say that one realization equals its average.

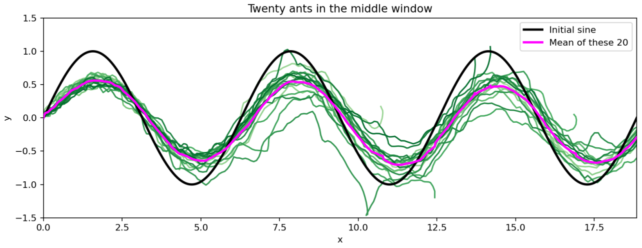



FIG. S14: Twenty consecutive ants from the middle window of Fig. S13(b). Each green curve is one walk, and later ants in the window are darker. The black curve is the initial sine. The magenta curve is the average of these twenty walks, the curve that enters the window mean. The individuals scatter about that average.

###### *S20.1.4. Instantaneous Weber steering with heading noise*

The walks in Fig. 2 of the main text use the memory rule. The same fixed pheromone field can also be followed with the instantaneous Weber rule, $\dot{\theta} = g\delta$, and heading noise of the same kind. Figure S15 shows that comparison. The noise there is $\sigma = 0.50$ radians per frame, greater than the $\sigma = 0.30$ radians per frame used for the memory rule in Fig. 2. The paths still follow the experimental arc, so this rule also works once noise is added to a fixed trail.

The deviations differ. Under the instantaneous rule an ant that leaves the trail is turned back immediately, because the turn is set by the contrast itself. Under the memory rule the ant may roam away from the trail and even trace a loop before returning. Those longer excursions are the ones seen in the black experimental paths.

##### S20.2. Stochastic regime

In Regime II of the experiments, individual ants occasionally leave an established curved trail and travel along a shorter path that reconnects with another portion of it (Sec. S12). The crossings are visible in the long-time occupancy map [Fig. S9(b)] and in the raw trajectories [Fig. S10(a)]. We ask whether such shortcuts can arise from heading fluctuations alone, and whether their occurrence distinguishes the memory-based steering rule from the instantaneous Weber-contrast rule of Perna et al. The key distinction is not how strongly the two rules respond to an initial perturbation, but whether a sustained lateral pheromone signal continues to turn the ant back toward the original trail.

We test the two rules on the same fixed sinusoidal pheromone trail, of amplitude 1 and period $\pi$. The shorter period provides bends that can be bypassed within the simulated observation window; it is a choice of test geometry, not the mechanism responsible for short-

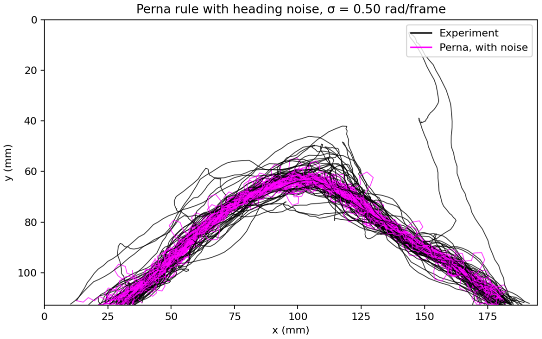


FIG. S15: Instantaneous Weber steering on the pheromone field of Fig. 2 of the main text, with heading noise $\sigma = 0.50$ radians per frame. Black curves are the experimental ants. Magenta curves use $\dot{\theta} = g\delta$ and the same gain and turn limit as the memory-rule simulations in that figure. The magenta paths stay on the arc: a departure is corrected at once.

cut formation. Sixteen ants start at the origin with headings tangent to the sine. All sensing, walking, noise, and turn-limit parameters are those specified above: in particular, $\sigma = 0.30$ radians per step, and the maximum angular increment is $120^\circ$. The pheromone field is held fixed, so a crossing is an individual response to the existing trail, not the consequence of depositing or reinforcing a new path. In the absence of noise, both rules follow the bends of this trail.

For the memory model, the heading update is Eq. (S97), with the memory updated according to Eq. (S96). For the instantaneous comparison we use

$$\theta^{n+1} = \theta^n + g\,\delta^n\,dt + \sigma\xi^n. \tag{S105}$$

When the stored contrast is zero, the first deterministic increment of the memory rule is also $g\delta^n\,dt$. The comparison therefore gives the two rules the same response to that initial signal. Both models use the same heading-noise distribution and turn limit. Their subsequent responses differ because only the memory model subtracts the recent contrast history.

Figure S16 shows the resulting paths. Under the memory rule, some noisy departures develop into trajectories that bypass a trough or swing past a crest and reconnect farther along the trail [Fig. S16(a)]. Under the instantaneous rule, the sampled trajectories remain close to the prescribed wave [Fig. S16(b)]. In the displayed realization, the memory rule bypasses approximately one bend in nine, whereas no comparable shortcuts occur with instantaneous steering. These observations are specific to the tested parameters and finite sample; they do not imply that sufficiently strong noise could never produce a shortcut under the instantaneous rule.

The difference can be understood directly from the steering equations. First consider an excursion during which the ant senses an approximately constant, nonzero contrast, $\delta^n \simeq \delta_0$, for several successive steps. Such an interval can occur when a perturbed trajectory passes to one side of the pheromone ridge. Under instantaneous steering, the deterministic angular increment remains

$$\Delta\theta^n_{\text{inst}} \simeq g\,\delta_0\,dt. \tag{S106}$$

It therefore accumulates for as long as the ridge remains on that side. The turn continually acts to redirect the ant, opposing a departure that would otherwise bypass the bend.

For the memory rule, by contrast, Eq. (S96) gives, under the same constant-contrast approximation,

$$\delta^n_m = \delta_0 + (\delta^0_m - \delta_0)(1 - \eta)^n. \tag{S107}$$

Consequently, before application of the turn limit, the deterministic angular increment is

$$\Delta\theta^n_{\text{mem}} = g\,dt\,(\delta_0 - \delta^0_m)(1 - \eta)^n. \tag{S108}$$

Although the ant continues to sense a nonzero lateral contrast, its turning response decays as the stored contrast catches up with the current one. Summing over $N$ steps gives

$$\theta^N_{\text{mem}} - \theta^0_{\text{mem}} = g\tau\,(\delta_0 - \delta^0_m)\left[1 - (1 - \eta)^N\right] \tag{S109}$$

for the deterministic contribution, whereas the instantaneous rule accumulates $Ng\,dt\,\delta_0$. Thus, for a sustained contrast, instantaneous steering produces an ongoing turn, while memory-based steering produces a transient turn that saturates.

The same result has a particularly transparent continuous-time form. For time steps small compared with the memory time, $(1 - dt/\tau)^{t/dt}$ approaches $e^{-t/\tau}$, and the discrete updates above approach the continuous steering law of the main text. The memory state relaxes exponentially,

$$\delta_m(t) = \delta_0 + [\delta_m(0) - \delta_0]e^{-t/\tau}, \tag{S110}$$

so that

$$\dot{\theta}_{\text{mem}}(t) = g[\delta_0 - \delta_m(0)]e^{-t/\tau}, \qquad \Delta\theta_{\text{mem}}(t) = g\tau[\delta_0 - \delta_m(0)](1 - e^{-t/\tau} \text{[illegible]} \tag{S111}$$

By comparison, $\Delta\theta_{\text{inst}}(t) = g\delta_0 t$. Thus the memory model's restoring angular velocity decays exponentially even while the sensed contrast remains nonzero, whereas instantaneous steering keeps turning. Equations (S107)–(S109) are the corresponding exact discrete-step results; the exponential is their continuous-time limit.

The distinction is more general than the constant-contrast approximation. From Eq. (S2), $\delta^n - \delta^n_m = (\tau/dt)(\delta^{n+1}_m - \delta^n_m)$, so the deterministic part of Eq. (S97) equals $g\tau$ times the memory increment. Those increments telescope:

$$\theta^N - \theta^0 = g\tau\,(\delta_m^N - \delta_m^0) + \sigma \sum_{n=0}^{N-1} \xi^n, \tag{S112}$$

provided the angular increments are not clipped. The corresponding expression for instantaneous steering is

$$\theta^N - \theta^0 = g\,dt \sum_{n=0}^{N-1} \delta^n + \sigma \sum_{n=0}^{N-1} \xi^n. \tag{S113}$$

The memory model therefore responds to the net change in its internal contrast state, rather than integrating the contrast itself. Because the Weber contrast and its leaky average are bounded, its accumulated *deterministic* heading change is bounded in the absence of clipping, even over an extended interval. The instantaneous model has no analogous bound on the accumulated deterministic turn when the contrast retains one sign. Turn clipping modifies these identities on steps that reach the angular limit, but not the underlying distinction between adaptation and persistent steering.

This difference explains how heading noise can initiate a shortcut. A random kick may orient an ant across the interior of a bend rather than along the local tangent. During that crossing, the pheromone ridge may remain predominantly to one side. Instantaneous steering keeps responding to that offset and tends to bend the trajectory back toward the ridge. Memory-based steering initially responds as well, but the response weakens if the contrast persists without changing substantially. The ant can then retain enough of its perturbed heading to reach a downstream section of the trail before being redirected. A delayed response can also carry an ant beyond a crest: when the sensed contrast changes, the stored value still reflects the preceding part of the trajectory. In either case, the relevant mechanism is the temporal adaptation of steering, not a special relation between the sine wavelength and the memory length.

The constant-contrast calculation is a local mechanistic explanation, not an exact solution for a shortcut: the contrast along a real crossing depends on the ant's position and heading, and need not remain constant. Whether a departure actually reconnects downstream depends on that evolving signal, the trail geometry, and the noise realization. The simulations establish that, for the matched conditions tested here, the memory rule permits such crossings whereas instantaneous contrast steering keeps the sampled ants near the prescribed path. This provides a microscopic route to the shortcut trajectories observed in experimental Regime II, even before feedback from pheromone deposition is included. It does not by itself model the subsequent collective reinforcement or selection of a shortcut.

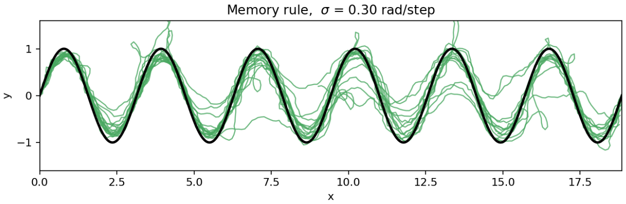


(a) Memory rule. Some paths cut a trough or pass a crest.

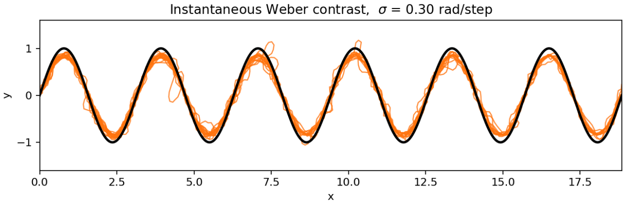


(b) Instantaneous Weber contrast. Paths stay on the sine.

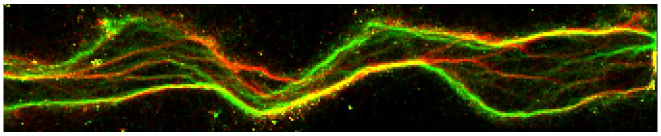

(c) Experiment 20170612, occupancy averaged over the 5 minutes around 70 min. Red and green are the two traffic directions.

FIG. S16: Heading noise on a fixed sine of period $\pi$, with $\sigma = 0.30$ radians per step. The black curve in (a) and (b) is the guide, and the walks do not update it. (a) Memory rule. (b) Instantaneous Weber contrast. (c) Late-time experiment. The crossings across the wave are the shortcuts of Regime II.

#### S21. HOW PHASE DRIFT FACILITATES STOCHASTIC SHORTCUTS

The continuous evolution of Regime I may itself facilitate the emergence of Regime II. As the two counter-propagating lanes drift in phase, they reshape the pheromone landscape, making alternative connections between different portions of the trails increasingly accessible. Consequently, heading fluctuations that initially produce shortcuts only rarely can become much more effective, even though the fluctuations themselves remain unchanged. This suggests that the stochastic regime is not independent of the preceding linear evolution: the phase drift of Regime I may progressively create the conditions for its own breakdown.

To test this mechanism, we simulated ants walking on two sinusoidal pheromone trails with controlled relative displacement. The steering parameters are those of the macroscopic rewriting. The heading noise is the kick already used for the single-ant paths, $\sigma = 0.30$ radians per frame. One rewriting step covers essentially the same distance as one such frame, so the kick in these runs is

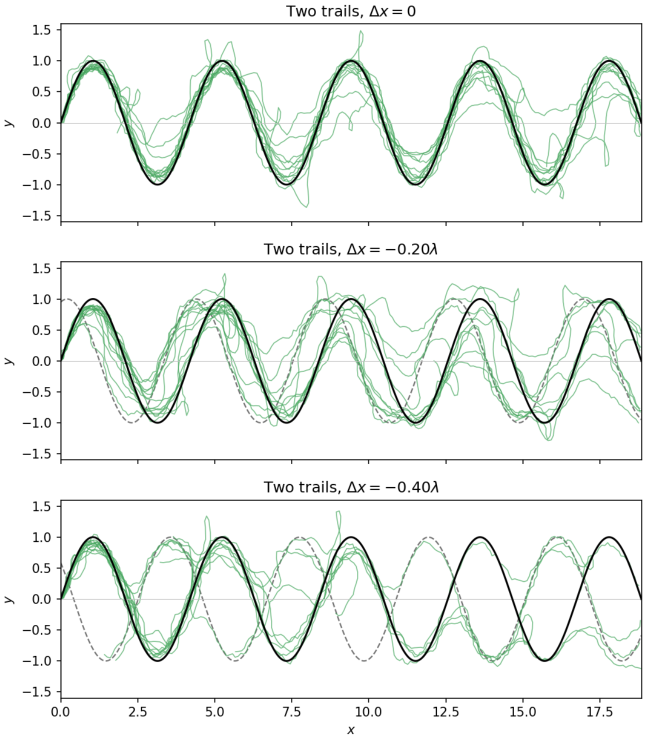


FIG. S17: **Phase drift facilitates shortcuts.** Simulated trajectories with the macroscopic steering parameters and heading noise $\sigma = 0.30$ radians per rewriting step, on a sine of wavelength $4\pi/3$. Ants move toward increasing $x$ along the initial trail (solid black), while the second trail (dashed) is displaced in the opposite direction.

$\sigma = 0.30$ radians per step. The wavelength is $\lambda = 4\pi/3$. Each configuration contains 200 ants. A shortcut runs from a crest of one trail to the next crest of the other, or from a trough to the next trough, and does not cross $y = 0$. When the trails coincide, such shortcuts are rare: 4 of 1237 evaluated intervals (0.3%). At a shift of $0.1\lambda$, the fraction is about 0.6%, twice as large (Figs. S17 and S18). This fraction is the probability that an ant creates a shortcut while following the pheromone trail. Once a shortcut is deposited, later ants can follow it, so this doubling is enough to make entry into Regime II much easier. The steering rule and the noise are the same in every case, so the change at $0.1\lambda$ comes from the geometry. In these units the sensing length is a fraction of the wavelength, and $0.1\lambda$ is about one sensing length. The same fraction of a much longer wave, with the sensing length held fixed, would not produce the same increase.

The same dependence appears for two straight, parallel pheromone trails (Fig. S19). The ant starts on one trail and walks with the same memory-based steering rule and the same heading noise. Both trails contribute to the pheromone it senses, so the trail it leaves pulls it back and the other trail pulls it across. The fraction that reach the second trail falls with the separation: all 200 at 5 mm, 98 of 200 at 24 mm, and 1 of 200 at 41 mm. The sensing length is about 7 mm, so crossings become strongly suppressed at separations of several sensing lengths. Together, the results illustrate how phase drift can facilitate shortcuts by bringing alternative pheromone-rich paths within reach of stochastic excursions.

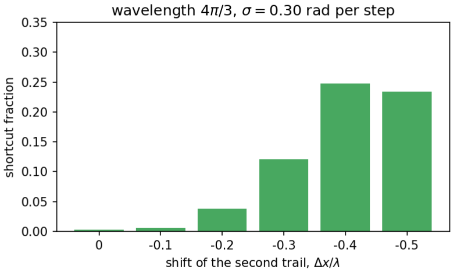


FIG. S18: **Shortcut fraction against the relative displacement.** Fraction of jumps from a crest of one trail to the next crest of the other, or from a trough to the next trough, that stay on the same side of $y = 0$. Two hundred ants are used at each displacement. Negative $\Delta x$ is a shift opposite to the walking direction.

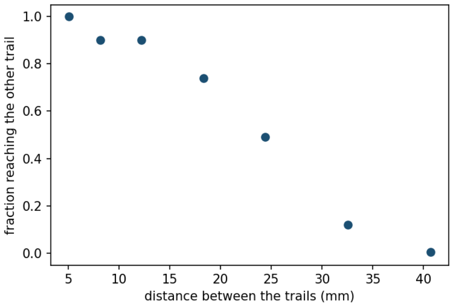


FIG. S19: **Accessibility of a neighboring pheromone trail.** Fraction of 200 simulated ants reaching a second straight trail. The separation is in millimeters. Same memory-based steering rule and heading noise as in Fig. S17.

This mechanism also suggests a timescale connecting the two regimes. In the sinusoidal simulations, a shift of $0.1\lambda$ doubles the shortcut fraction, from about 0.3% to about 0.6%. If the two lanes drift at a relative rate $\Delta b = b_+ - b_-$, the time required to accumulate a shift $f\lambda$ is

$$t_{\text{access}} = \frac{f\lambda}{|\Delta b|}. \tag{S114}$$

The fraction $f$ is fixed by the experiments. It is the average of $T/(\lambda/|\Delta b|)$, where $T$ is the duration of Regime I. For the 14 experiments with $|\Delta b| \geq 0.1\ \text{mm min}^{-1}$ that average is $0.13 \pm 0.06$, so Eq. (S114) matches the length of Regime I for $f \approx 0.13$. The uncertainty is the standard deviation over those experiments. The expression assumes that the Regime I drift rate persists until the shift reaches $f\lambda$. This fraction is the probability that an ant creates a shortcut while following the pheromone trail. Once a shortcut is deposited, later ants can follow it, so this doubling is enough to make entry into Regime II much easier.

These results suggest a mechanism by which the continuous dynamics may promote their own breakdown. The phase drift of Regime I progressively increases the accessibility of alternative routes; heading fluctuations allow individual ants to discover them; and subsequent pheromone reinforcement can turn occasional shortcuts into persistent paths. The stochastic regime may therefore emerge not simply after the linear regime, but partly *because of* the geometric evolution produced by it.

#### S22. THE PHEROMONE KERNEL

In the simulations, the pheromone intensity at a point is the sum of contributions from the trail laid by the preceding ants. Each contribution decays exponentially with the distance from its source,

$$P(\mathbf{r}) = A \int_{\text{trail}} \exp\left(-\frac{|\mathbf{r} - \mathbf{r}'|}{\ell}\right) ds', \tag{S115}$$

where $\mathbf{r}'$ is a point along a trajectory, $ds'$ the corresponding line element, $A$ the pheromone strength, and $\ell$ the decay length. We take $\ell$ of order the distance between the antennae. Sec. S9 shows how different choices of $\ell$ affect the bidirectional simulations.

#### S23. KRISHNAN AND MAHADEVAN'S TRAIL-FOLLOWING LAW

Krishnan and Mahadevan [16] derive a local trail-following law in which the turning rate of an agent is

$$\omega^{\text{tf}} = \beta \, \nabla \log \phi \cdot \begin{pmatrix} -\sin\Theta \\ \cos\Theta \end{pmatrix}, \tag{S116}$$

with $\phi$ the pheromone concentration and $\Theta$ the heading. The vector $(-\sin\Theta, \cos\Theta)$ is the leftward normal. The factor $\nabla \log \phi$ makes the turn depend on relative rather than absolute concentration, which they note is the form expected from Weber–Fechner sensing.

Place the antennae a small distance $a$ to either side of the body. The left and right signals are then the first-order samples

$$S_L \simeq \phi + a\,\hat{\mathbf{n}} \cdot \nabla\phi, \qquad S_R \simeq \phi - a\,\hat{\mathbf{n}} \cdot \nabla\phi, \tag{S117}$$

with $\hat{\mathbf{n}} = (-\sin\theta, \cos\theta)$. The Weber contrast of the main text, $\delta = (S_R - S_L)/(S_R + S_L)$, becomes

$$\delta = \frac{S_R - S_L}{S_R + S_L} \simeq -a\,\hat{\mathbf{n}} \cdot \nabla \log \phi. \tag{S118}$$

Equation (S116) is therefore a turn proportional to $\delta$. Up to the sign that fixes which way a positive turn points, it is the instantaneous Weber rule $\dot{\theta} \propto \delta$, the long-memory limit of the steering model. It has no second timescale. A contrast that does not change keeps producing the same turn, and the rewriting simulations of Sec. S11 show that this law shortens a wave without the measured longitudinal drift and thus not compatible with trail straightening in the ant species studied here.

#### S24. TOWARDS A DIRECT MEASUREMENT OF THE MEMORY DURATION

The trail data determine the memory only together with the gain. The steering rule also predicts the response to a contrast that is held constant.

If one holds the ant's antennae at a constant contrast value $\delta_0$ for $t \geq 0$, with the memory initially at rest, $\delta_m(0) = 0$. Equation (S1) integrates to

$$\delta_m(t) = \delta_0 \left(1 - e^{-t/\tau}\right), \tag{S119}$$

and the turning rate is

$$\dot{\theta}(t) = g\,\delta_0\,e^{-t/\tau}. \tag{S120}$$

The heading approaches a finite angle,

$$\Delta\theta(\infty) = g\delta_0\tau, \tag{S121}$$

and then stops changing.

The decay time in Eq. (S120) is $\tau$ itself. It does not depend on the gain $g$ or on the size of the contrast $\delta_0$. The present experiments fix only the combination $g\tau C$.

An instantaneous rule, $\dot{\theta} = g\delta$, predicts a constant turning rate for as long as the contrast is held. The memory rule predicts a turning rate that decays, with decay time $\tau$.

---
